# Platelet multiomics defines a RUNX1 dysfunction signature that informs variant interpretation in familial platelet disorder

**DOI:** 10.64898/2026.12.03.770937

**Authors:** Ana Catarina Menezes, Reynold Yu, Ronald J. Holewinski, Natalie T. Deuitch, Abdel G. Elkahloun, Shawn N. Chong, Kathleen M. Craft, Derek E. Gildea, Thorkell Andresson, Jing Huang, Tyra G. Wolfsberg, Paul P. Liu

## Abstract

Familial platelet disorder with associated myeloid malignancy (FPDMM, or RUNX1-FPD) is caused by germline *RUNX1* variants and characterized by thrombocytopenia, platelet dysfunction, and leukemia predisposition. The molecular basis of platelet dysfunction is incompletely defined, and interpreting *RUNX1* variants of uncertain significance (VUS) remains challenging. We profiled purified platelets from 41 individuals with germline *RUNX1* variants (28 families) and 11 controls by RNA sequencing and quantitative proteomics. RNA sequencing identified 1,501 differentially expressed genes in platelets with pathogenic or likely pathogenic *RUNX1* variants versus controls, predominantly downregulated and enriched for platelet functions and RUNX1-associated genes. Proteomics identified 377 differentially abundant proteins, with reduced hemostatic, granule, and cytoskeletal proteins and increased mitochondrial respiratory proteins. Transcriptomic and proteomic changes were strongly concordant, with 98% of jointly significant features changing in the same direction. Projecting VUS samples onto these signatures classified 2 of 6 VUS as FPD-like and 4 as control-like, with complete cross-platform agreement. These calls agreed with *in vitro* functional data where available and classified a splice-site variant, which those assays could not assess, as FPD-like. Platelet multiomics thus defines a molecular signature of RUNX1 dysfunction and provides a complementary functional readout for germline *RUNX1* variant interpretation, especially outside the Runt-homology domain.

**Key Points:**

- Platelet transcriptomics and proteomics show concordant changes in platelet function programs in RUNX1-FPD.
- Platelet profiling offers functional evidence for interpretation of *RUNX1* variants of uncertain significance, including those established assays cannot assess.

## Introduction

Familial platelet disorder with associated myeloid malignancy (FPDMM, OMIM 601399; or RUNX1-FPD) is an autosomal dominant condition caused by heterozygous germline pathogenic or likely pathogenic (P/LP) *RUNX1* variants.^1^ Affected individuals typically have lifelong mild-to-moderate thrombocytopenia, qualitative platelet defects, bone marrow dysmegakaryopoiesis, and a 35-45% lifetime risk of hematological malignancy.^1–5^ Malignancy can develop from early childhood through late adulthood.^3,6,7^ Patients also have an increased rate and earlier onset of clonal hematopoiesis of indeterminate potential (CHIP).^8–10^ In 2019, we launched a longitudinal natural history study that has enrolled more than 150 families with germline *RUNX1* variants. This represents the largest prospective cohort to date aiming to characterize disease biology and improve clinical care.^2^

As germline sequencing becomes routine, many variants are classified as variants of uncertain significance (VUS), particularly for *RUNX1,* where most variants are private.^11,12^ Unresolved VUS have implications for diagnosis, risk management, genetic counseling, and family planning.^13^ The ClinGen Myeloid Malignancy Variant Curation Expert Panel (MM-VCEP) has developed and refined *RUNX1*-specific curation rules, in which functional evidence can support classification.^14–16^ While these functional assays have substantially improved classification, they do not yield conclusive results for all variants.^13^ Functional approaches using a disease-relevant cell type could therefore help resolve these remaining cases.

Circulating platelets are anucleate cell fragments derived from megakaryocytes that function in hemostasis and inflammation.^17^ Although incapable of *de novo* transcription, platelets retain diverse megakaryocyte-derived mRNAs and functional translational machinery.^18^ Platelet dysfunction is a hallmark of RUNX1-FPD. In our natural history study cohort, affected individuals had reduced platelet counts, granule abnormalities on electron microscopy, and impaired platelet aggregation to one or more agonists by lumiaggregometry.^2^ However, the molecular mechanisms underlying RUNX1 dysfunction in platelets have not been fully elucidated.

Given their role in disease and relative accessibility, platelets are a practical and informative model for studying RUNX1 pathophysiology. Furthermore, advances in omics technologies enable their molecular characterization. Combined platelet transcriptomic and proteomic profiling has provided mechanistic insight in healthy individuals^19^ and in platelet disorders such as gray platelet syndrome,^20^ but has not been applied to RUNX1-FPD. Prior studies of platelets from individuals with germline *RUNX1* variants have involved small cohorts and examined either the transcriptome^21,22^ or the proteome,^23,24^ but not both. These studies, together with work on individual RUNX1 targets,^25–32^ have implicated granule biogenesis and secretion, signaling, and cytoskeletal organization in RUNX1-FPD platelet dysfunction, but how consistently these changes are seen across patients and variants is unknown. Here, we performed paired platelet transcriptomic and proteomic profiling in a large cohort of individuals with P/LP *RUNX1* variants and healthy controls to define the molecular phenotype of RUNX1-FPD. We then projected VUS samples onto this signature to support variant interpretation. Together, this work defines the platelet molecular landscape of RUNX1-FPD and supports platelet multiomics as a complementary strategy for interpreting VUS.

## Methods

### Study cohort

Participants were enrolled in the NIH RUNX1-FPD natural history study (ClinicalTrials.gov NCT03854318), approved by the NIH IRB, with written informed consent obtained in accordance with the Declaration of Helsinki. The cohort included individuals with germline *RUNX1* variants classified as P, LP, or VUS, together with controls (unaffected family members and healthy blood bank donors). Platelet counts were unavailable for blood bank controls and treated as missing. Platelets were used for bulk RNA-seq, TMT-based proteomics, or both, depending on material availability. Blood collection and platelet isolation are detailed in Supplementary Methods.

### RNA sequencing

Total RNA from purified platelets was rRNA-depleted and sequenced in 3 batches on an Illumina NextSeq 2000 (Illumina, San Diego, CA). Differential expression analysis was performed using DESeq2, with sequencing batch included as a covariate. Genes with Benjamini-Hochberg adjusted *P* < .05 and |log_2_ fold change (FC)| > 1 in P/LP vs controls were considered differentially expressed. Library preparation, alignment, and processing details are in Supplementary Methods.

### Quantitative proteomics

Platelet proteins were labeled with TMTpro reagents (Thermo Fisher Scientific, Waltham, MA) across three 18-plex experiments, each including a pooled reference. Controls, P/LP, and VUS were balanced across plexes. Reporter-ion intensities were normalized within each channel and scaled to the pooled reference by internal reference scaling.^33^ Differential abundance was analyzed with limma, and proteins with adjusted *P* < .05 and |log_2_FC| > 0.4 in P/LP vs controls were considered differentially abundant. Additional details are in Supplementary Methods.

### Functional enrichment and RUNX1 target analysis

Over-representation and ranked-list enrichment analyses were performed with clusterProfiler and ReactomePA against Reactome and Gene Ontology (GO) Biological Process terms, separately for up- and downregulated features. RUNX1 targets were defined from a primary human megakaryocyte ChIP-seq dataset (GSE24674; 5,706 genes), and gene set enrichment was assessed against features ranked by the DESeq2 Wald statistic (RNA) or the limma moderated *t* statistic (protein).

### Transcriptome-proteome integration

Transcriptomic and proteomic results were matched by gene symbol, and RNA and protein fold changes were compared by Pearson correlation. Features were called concordant when they met platform-specific significance thresholds and changed in the same direction. Directional concordance was tested by one-sided exact binomial test. For RNA-defined dysregulated RUNX1 targets that were also quantified by proteomics, the direction of protein change was assessed by one-sided Wilcoxon signed-rank and binomial tests.

### VUS projection

VUS samples were projected independently onto the transcriptomic and proteomic P/LP vs control signatures using 5 complementary methods: hierarchical clustering, expression centroid correlation, *k*-nearest neighbors, principal component centroid distance, and singscore^34^. A platform-specific consensus call (Control-like or FPD-like) required agreement of at least 3 of the 5 methods. Performance was evaluated by leave-one-sample-out cross-validation, reclassifying each control and P/LP sample as a pseudo-VUS after recomputing the signature without it.

### Statistical analysis and data availability

Unless stated otherwise, tests were two-sided and multiple-testing correction used the Benjamini-Hochberg procedure. Analyses were performed in R v4.6.1. Detailed computational methods and software versions are provided in Supplementary Methods. Raw RNA-seq and proteomic data were deposited in dbGaP/AnVIL under accession phs004227.v1.p1, with appropriate access restrictions.

## Results

### Study cohort and multiomic profiling of RUNX1-FPD platelets

To define the molecular phenotype of RUNX1-FPD platelets, we performed paired transcriptomic and proteomic profiling on the same purified platelets from individuals with germline *RUNX1* variants and controls (Figure 1A). Platelet purity was confirmed for every sample (Supplementary Table 1). Samples were collected from 52 individuals, including 41 individuals with germline *RUNX1* variants representing 28 distinct families and 11 healthy controls. Twenty-six participants had P variants, 5 had LP variants, and 10 had VUS. Variants spanned multiple functional domains, including the Runt homology domain and C-terminal regulatory regions, and comprised missense (n=11), nonsense (n=7), frameshift (n=9), in-frame deletion (n=1), splice-site (n=4), and multi-exonic deletions (n=9) (Figure 1B). Platelet RNA was profiled in 43 samples and protein in 51. After QC removed 5 RNA-seq samples (poor integrity or low read counts) and 2 proteomic samples (low signal), the final datasets included 38 RNA-seq and 49 proteomic samples, with 35 participants on both platforms. To define a molecular signature of RUNX1-FPD, discovery analysis compared P/LP carriers with controls (28 RNA-seq and 39 proteomic samples), excluding VUS. The 10 VUS samples were then projected onto this signature for functional classification. Detailed variant and platform information for each participant is provided in Table 1.

**Figure 1.**
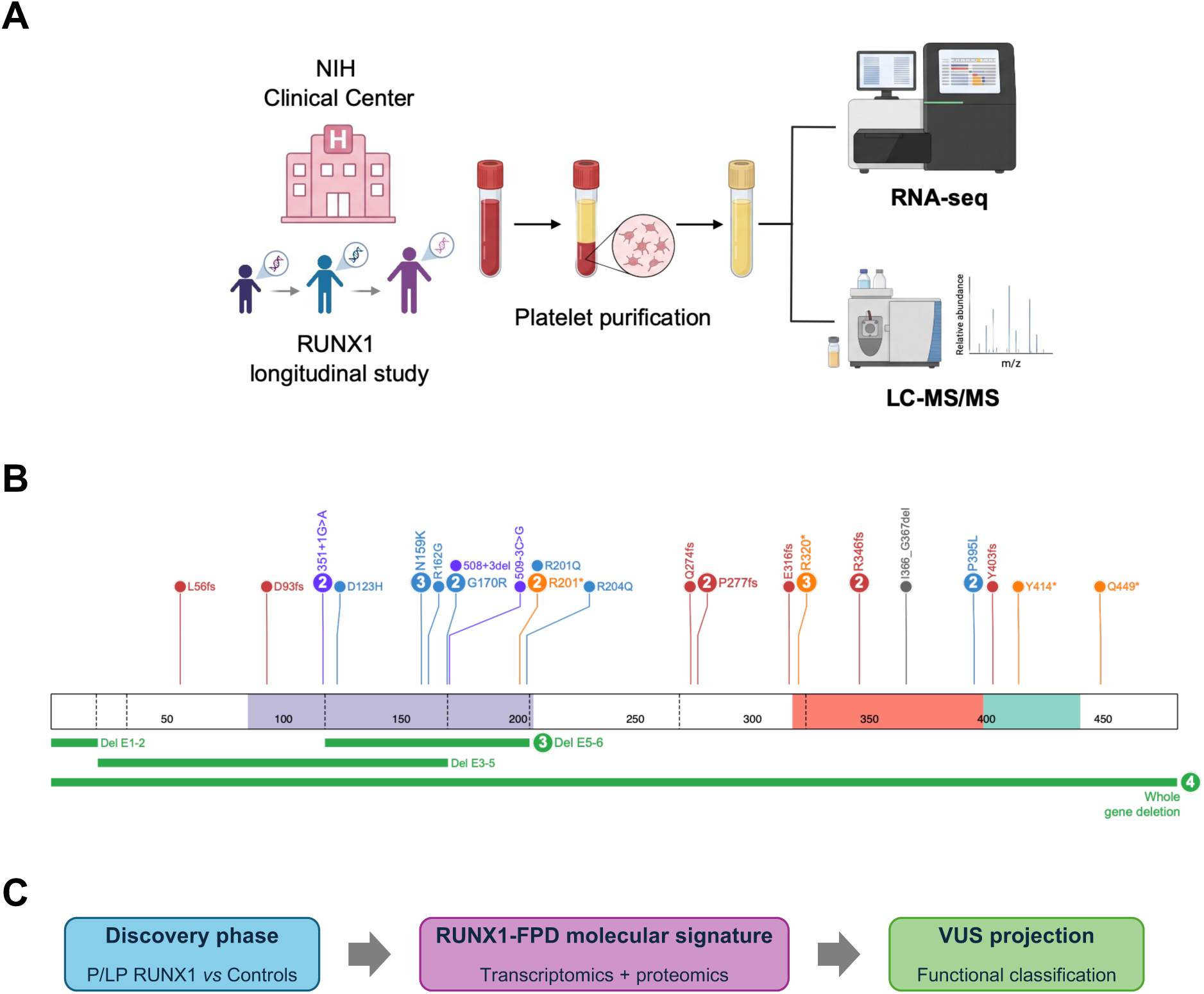
Study cohort and design for multiomics profiling of RUNX1-FPD platelets. (A) Schematic of the experimental workflow. Participants enrolled in the NIH RUNX1 longitudinal natural history study (NCT03854318) underwent blood collection followed by platelet purification. Purified platelets were analyzed in parallel by bulk RNA-seq and tandem mass tag (TMT)-based proteomics for transcriptomic and proteomic profiling, respectively. Created in BioRender. Menezes, C. (2026) https://BioRender.com/5hnjxy5. (B) Distribution of germline *RUNX1* variants identified in the study cohort across the RUNX1 protein (NP_001745.2), including point mutations, small insertions/deletions, splice-site variants, and multi-exonic deletions. Numbered circles denote the number of individuals carrying the corresponding variant. The Runt homology domain (lavender), transactivation domain (coral), and the inhibitory domain (teal) are highlighted. (C) Overview of the analysis strategy. Pathogenic and likely pathogenic (P/LP) *RUNX1* variant carriers were compared with healthy controls in the discovery phase to define a RUNX1-FPD molecular signature integrating transcriptomic and proteomic data. Variants of uncertain significance (VUS) were subsequently projected onto the molecular signature for functional classification.

**Table 1.** Clinical, demographic and platform information on RUNX1-FPD patients included in this study.

| **Subject code** | **Condition** | **DNA change** | **Protein change (p.)** | **Class** | **Stage** | **Sex** | **Age** | **Platelet counts (x10<sup>9</sup>/L)** | **RNA-seq** | **Proteomics** |
|---|---|---|---|---|---|---|---|---|---|---|
| 80.4 | Control | NA | NA | NA | NA | Female | 72 | 243 | • | • |
| CTRL1 | Control | NA | NA | NA | NA | Male | 62 | NA | • | • |
| CTRL2 | Control | NA | NA | NA | NA | Female | 34 | NA | • | • |
| CTRL3 | Control | NA | NA | NA | NA | Male | 79 | NA | • | • |
| 21.2 | Control | NA | NA | NA | NA | Female | 39 | 205 | • | • |
| 88.3 | Control | NA | NA | NA | NA | Female | 49 | 303 | • | • |
| 3.2 | Control | NA | NA | NA | NA | Female | 45 | 238 | • | • |
| 42.5 | Control | NA | NA | NA | NA | Female | 37 | 304 | • | • |
| CTRL4 | Control | NA | NA | NA | NA | Male | 24 | NA |  | • |
| 125.3 | Control | NA | NA | NA | NA | Female | 61 | 283 | • | • |
| 121.2 | Control | NA | NA | NA | NA | Female | 61 | 215 |  | • |
| 21.1 | FPD | 1208_1322del | Y403fs | LP | baseline | Male | 10 | 92 | • | • |
| 125.1 | FPD | 945del | E316fs | LP | CHIP | Male | 22 | 102 | • | • |
| 126.3 | FPD | 1035_1036dup | R346fs | LP | baseline | Female | 46 | 115 |  | • |
| 126.1 | FPD | 1035_1036dup | R346fs | LP | CHIP | Female | 21 | 127 |  | • |
| 167.1 | FPD | 1345C>T | Q449* | LP | baseline | Female | 34 | 318 |  | • |
| 105.6 | FPD | Deletion exons 5-6 | NA | P | baseline | Male | 34 | 87 | • | • |
| 80.1 | FPD | 21q22.11-12del | NA | P | CHIP | Female | 37 | 100 | • | • |
| 37.1 | FPD | 21q22.12del | NA | P | baseline | Male | 17 | 124 | • |  |
| 37.2 | FPD | 21q22.12del | NA | P | CHIP | Female | 46 | 93 | • |  |
| 105.14 | FPD | Deletion exons 5-6 | NA | P | baseline | Male | 29 | 127 | • | • |
| 105.8 | FPD | Deletion exons 5-6 | NA | P | CHIP | Male | 41 | 127 | • | • |
| 111.1 | FPD | 611G>A | R204Q | P | CHIP | Female | 39 | 126 | • | • |
| 69.6 | FPD | 602G>A | R201Q | P | baseline | Female | 68 | 130 | • | • |
| 116.5 | FPD | Deletion exons 1-2 | NA | P | baseline | Male | 32 | 145 |  | • |
| 29.2 | FPD | 484A>G | R162G | P | CHIP | Female | 37 | 200 |  | • |
| 35.4 | FPD | 1242C>G | Y414* | P | baseline | Female | 57 | 264 |  | • |
| 88.1 | FPD | 820del | Q274fs | P | CHIP | Male | 54 | 57 | • | • |
| 3.1 | FPD | 958C>T | R320* | P | baseline | Male | 15 | 115 |  | • |
| 3.3 | FPD | 958C>T | R320* | P | baseline | Male | 42 | 149 | • | • |
| 3.4 | FPD | 958C>T | R320* | P | baseline | Male | 9 | 161 |  | • |
| 40.3 | FPD | 277dup | D93fs | P | CHIP | Male | 44 | 61 | • | • |
| 54.2 | FPD | 601C>T | R201* | P | CHIP | Female | 32 | 106 | • | • |
| 54.5 | FPD | 601C>T | R201* | P | CHIP | Female | 28 | 159 | • | • |
| 42.2 | FPD | Deletion exons 3-5 | NA | P | baseline | Male | 39 | 119 |  | • |
| 60.11 | FPD | 830del | P277fs | P | baseline | Male | 20 | 150 | • | • |
| 60.1 | FPD | 830del | P277fs | P | baseline | Male | 21 | 174 | • | • |
| 128.1 | FPD | 166_196del | L56fs | P | baseline | Female | 44 | 153 | • | • |
| 12.5 | FPD | 508+3del | Splice site | P | baseline | Male | 46 | 74 |  | • |
| 24.2 | FPD | 21q22.12del | NA | P | CHIP | Female | 47 | 93 |  | • |
| 9.1 | FPD | 351+1G>A | Splice site | P | MGUS | Male | 64 | 88 |  | • |
| 9.3 | FPD | 351+1G>A | Splice site | P | CHIP | Female | 38 | 78 | • |  |
| 109.1 | FPD | 367G>C | D123H | VUS | baseline | Male | 69 | 50 | • | • |
| 4.1 | FPD | 508G>C | G170R | VUS | baseline | Female | 41 | 142 | • | • |
| 4.2 | FPD | 508G>C | G170R | VUS | CHIP | Female | 63 | 117 | • | • |
| 123.1 | FPD | 1098_1103del | I366_G367del | VUS | baseline | Male | 54 | 159 | • | • |
| 87.2 | FPD | 509-3C>G | Splice site | VUS | CHIP | Female | 43 | 125 | • | • |
| 5.9 | FPD | 477T>G | N159K | VUS | baseline | Female | 12 | 159 | • | • |
| 5.3 | FPD | 477T>G | N159K | VUS | baseline | Female | 54 | 119 | • | • |
| 5.2 | FPD | 477T>G | N159K | VUS | Myeloma | Female | 78 | 104 | • | • |
| 148.1 | FPD | 1184C>T | P395L | VUS | baseline | Female | 20 | 66 | • | • |
| 148.2 | FPD | 1184C>T | P395L | VUS | baseline | Female | 60 | 138 | • | • |

NA: not applicable; CHIP: Clonal hematopoiesis of indeterminate potential; MGUS: Monoclonal gammopathy of undetermined significance; baseline: no sign of CHIP or malignancy.

Cohort characteristics across the three groups are summarized in Supplementary Table 2. Both P/LP and VUS carriers showed significantly lower platelet counts than controls, consistent with RUNX1-FPD thrombocytopenia, with no P/LP–VUS difference. P/LP carriers trended younger than controls and VUS, while sex distribution did not differ significantly across groups. CHIP was detected in 13 of 31 P/LP carriers (42%) and 2 of 10 VUS carriers (20%), but in none of the 11 controls.

### Pathogenic and likely pathogenic RUNX1 variants define a distinct platelet transcriptomic signature

We first compared platelet RNA-seq profiles from P/LP carriers with healthy controls, excluding VUS from this discovery analysis, to define the core transcriptomic consequences of RUNX1 dysfunction (Figure 1C). Principal component analysis (PCA) showed clear separation between P/LP and control samples, indicating a distinct RUNX1-FPD platelet transcriptomic signature (Figure 2A).

**Figure 2.**
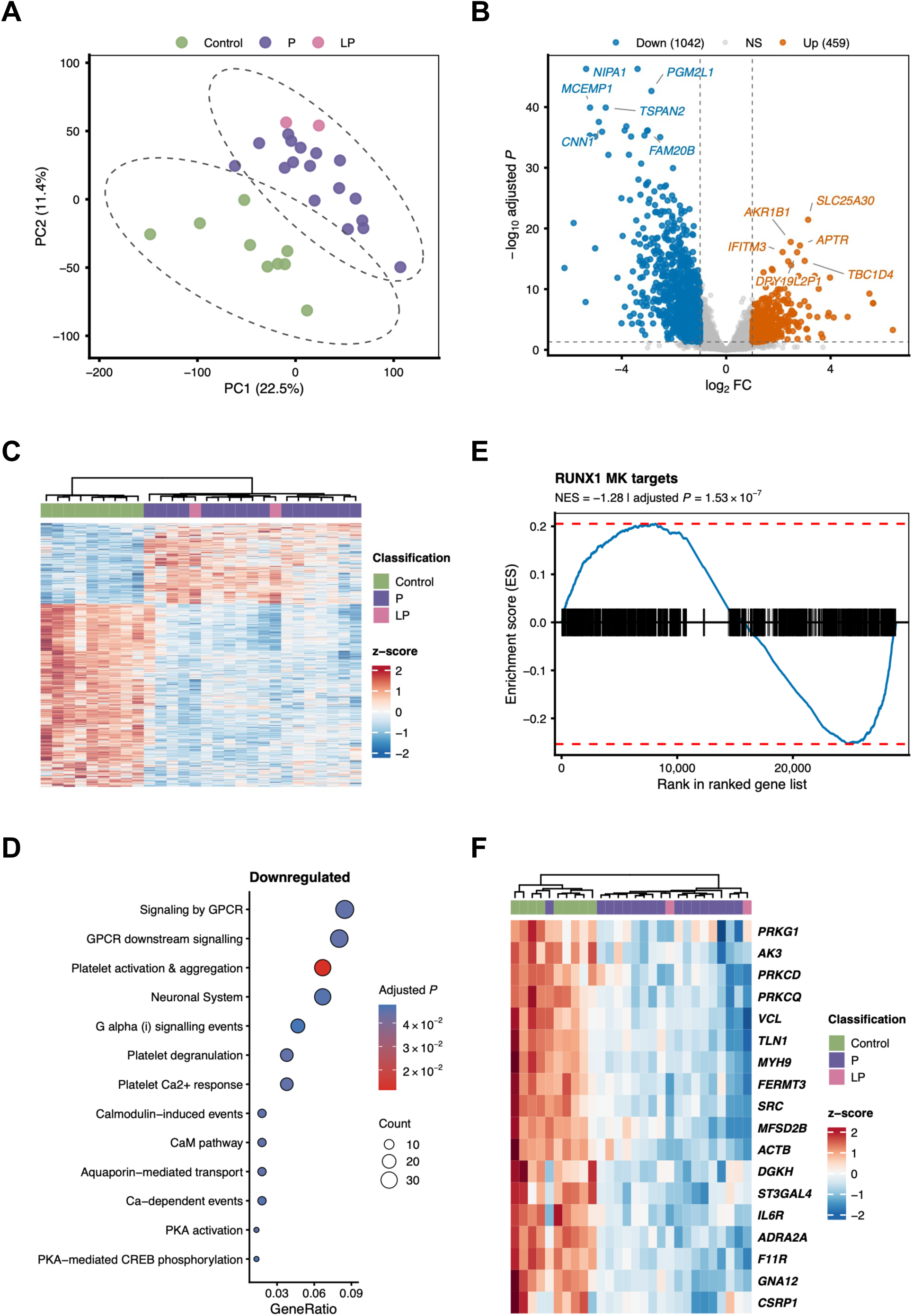
RUNX1-FPD platelets show broad transcriptomic dysregulation. Bulk RNA-seq was performed on purified platelets from individuals with RUNX1-FPD carrying P/LP germline *RUNX1* variants (n = 19) and healthy controls (n = 9). (A) Principal component analysis (PCA) of platelet transcriptomes, with samples colored according to classification. (B) Volcano plot showing differential gene expression in RUNX1-FPD (P/LP) vs control platelets. Differentially expressed genes were defined by adjusted *P* < .05 and |log_2_ fold change| > 1. Downregulated and upregulated genes are shown in blue and orange, respectively, and non-significant genes are shown in gray. Top-ranked genes are labeled. (C) Heatmap of differentially expressed genes across individual samples. Colors represent row-wise z-scores of variance-stabilized expression values. Sample classification is indicated by the top annotation. (D) Reactome pathway enrichment analysis of genes downregulated in RUNX1-FPD platelets. Up to 15 significantly enriched pathways are shown, ranked by GeneRatio. Dot size represents the number of dysregulated genes in each pathway, and color indicates the adjusted *P*. (E) Gene set enrichment analysis (GSEA) of RUNX1 target genes derived from a primary human megakaryocyte ChIP-seq dataset (GSE24674)^35^. Vertical ticks mark the positions of RUNX1 targets. Negative normalized enrichment score (NES) indicates enrichment of RUNX1 targets among downregulated genes. (F) Heatmap of RUNX1 megakaryocyte target genes that are both significantly downregulated in RUNX1-FPD platelets and associated with hemostasis/platelet Gene Ontology terms. Columns clustered by similarity, and classification annotation on top.

Differential expression analysis identified 1,501 genes significantly dysregulated in P/LP platelets compared to controls (adjusted *P* < .05, |log_2_ fold change (FC)| > 1), including 459 upregulated and 1,042 downregulated genes (Figure 2B). Downregulated genes predominated, accounting for nearly 70% of all changes. More importantly, unsupervised clustering of differentially expressed genes largely separated RUNX1-FPD from control samples (Figure 2C).

Reactome pathway analysis revealed that downregulated genes were significantly associated with core platelet functions, including platelet activation and aggregation, degranulation, and the platelet Ca^2+^ response, together with pathways involving G protein-coupled receptor (GPCR)-, Ca^2+^-, calmodulin-, cAMP-, and PKA-dependent signaling (Figure 2D). GO analysis highlighted hemostasis, coagulation, actin filament organization, homotypic cell-cell adhesion, and wound healing among downregulated genes (Supplementary Figure 1A). No significantly enriched GO biological processes were identified among upregulated genes.

We next asked whether these transcriptomic changes reflected loss of RUNX1 regulation. Using a RUNX1 target set defined from a human megakaryocyte ChIP-seq dataset (GSE24674),^35^ gene set enrichment analysis showed significant enrichment of RUNX1 megakaryocyte targets among downregulated genes (NES = −1.28, adjusted *P* = 1.53 x 10^-7^; Figure 2E). This result indicates that RUNX1-bound genes are shifted toward lower expression in RUNX1-FPD platelets. Intersection of the differentially expressed genes with the RUNX1 target gene set identified 259 significantly downregulated RUNX1-associated genes. GO analysis of those genes highlighted the same hemostatic and cytoskeletal programs (Supplementary Figure 1B). Furthermore, a curated set of downregulated RUNX1 target genes within hemostasis and platelet GO terms, including *TLN1*, *MYH9*, and *FERMT3*, robustly distinguished RUNX1-FPD from control platelets (Figure 2F). More broadly, the top dysregulated RUNX1 target genes, including *PIM1*, *HES1*, and *ID2*, showed consistent dysregulation in RUNX1-FPD platelets (Supplementary Figure 1C).

### Quantitative proteomics reveals broad remodeling of the RUNX1-FPD platelet proteome

We next characterized the platelet proteome of P/LP *RUNX1* carriers and controls by TMT-based quantitative proteomics. The platelet proteome separated P/LP samples from controls along PC1, reflecting global differences in protein abundance in RUNX1-FPD (Figure 3A). Platelet counts were lower in P/LP samples, as expected, but since proteomic input was normalized to a fixed platelet number, this separation reflects per-platelet composition rather than count. Consistent with this, the two most C-terminal variants (Y414* and Q449*), both with platelet counts > 200 x 10^9^/L, behaved differently: Y414* (P) maintained a pathogenic proteomic profile, whereas Q449* (LP) clustered with controls, suggesting that molecular changes can occur independent of platelet count (Supplementary Figure 2A).

**Figure 3.**
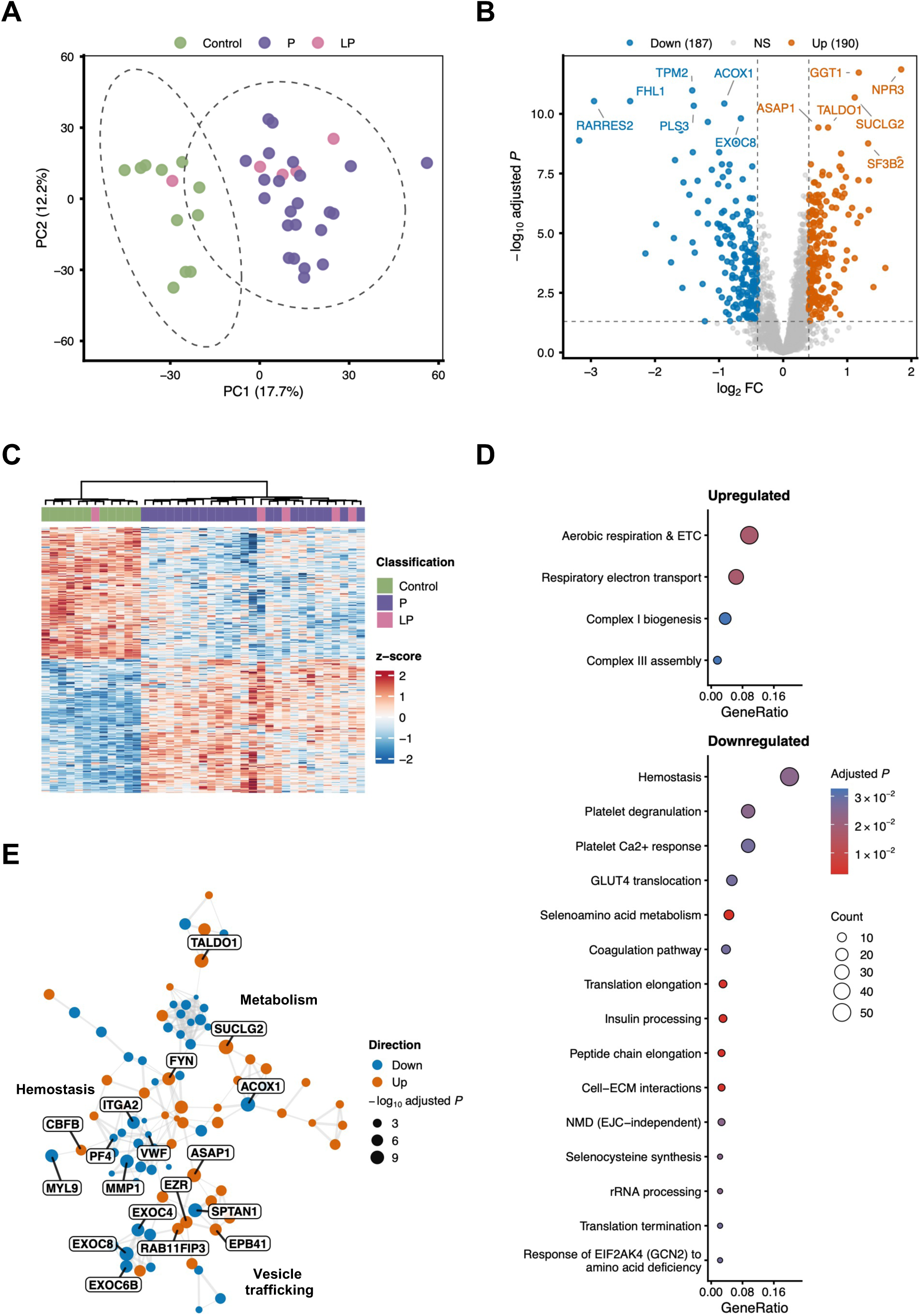
RUNX1-FPD platelets show broad proteomic remodeling. TMT-based quantitative proteomics was performed on purified platelets from individuals with RUNX1-FPD carrying P/LP germline *RUNX1* variants (n = 28) and healthy controls (n = 11). (A) PCA of platelet proteomes, colored by classification. (B) Volcano plot of differential protein abundance in RUNX1-FPD (P/LP) vs control platelets. Differentially abundant proteins were defined by adjusted *P* < .05 and |log_2_FC| > 0.4. Downregulated (blue) and upregulated (orange) proteins are highlighted, and non-significant proteins are shown in gray. Top-ranked proteins are labeled. (C) Heatmap of differentially abundant proteins across samples. Colors represent row-wise z-scores of normalized protein abundance, with sample classification indicated above. (D) Reactome pathway enrichment analysis of upregulated (top) and downregulated (bottom) proteins in RUNX1-FPD platelets. Up to 15 enriched terms are shown, ranked by GeneRatio. Dot size represents the number of dysregulated proteins per term, and color the adjusted *P*. (E) STRING protein-protein interaction network of differentially abundant proteins with at least 4 high-confidence interactions, organized into functional clusters (hemostasis, metabolism, and vesicle trafficking). Node color indicates direction of change (blue, downregulated; orange, upregulated), and node size the -log_10_ adjusted *P*. Selected proteins are labeled.

Differential protein abundance analysis identified 377 significantly dysregulated proteins in P/LP platelets compared to controls (adjusted *P* < .05, |log_2_FC| > 0.4), of which 187 (50%) were downregulated and 190 (50%) were upregulated (Figure 3B). In contrast to the transcriptomic data, where downregulated genes predominated (70%), the proteomic changes were more evenly distributed between up- and downregulation. Unsupervised clustering of differentially abundant proteins showed consistent separation of P/LP and control samples (Figure 3C).

Pathway enrichment analysis revealed coordinated perturbation of platelet function and metabolism. Downregulated proteins were enriched for platelet-specific functions, including hemostasis, platelet degranulation, the platelet Ca^2+^ response, and coagulation (Figure 3D). Upregulated proteins were enriched for mitochondrial and respiratory metabolism (aerobic respiration and electron transport, respiratory complex assembly). Downregulated proteins were also enriched for translation and ribosomal processes, including translation elongation and termination, nonsense-mediated decay, and rRNA processing, consistent with altered translation machinery. GO analysis identified downregulation of platelet-related processes, such as cell adhesion, cell-substrate adhesion, and actin cytoskeleton organization (Supplementary Figure 2B). Consistent with the enrichment results, STRING network analysis organized the differentially abundant proteins into functional clusters corresponding to hemostasis and platelet activation, metabolism, and vesicle trafficking, showing a clear downregulation of core hemostatic proteins including PF4, VWF and ITGA2 (Figure 3E).

We next examined RUNX1 targets within the platelet proteome. RUNX1 target downregulation, robustly detected in the transcriptome, showed the same direction at the proteome level (NES = −1.02; Supplementary Figure 2C) but did not reach significance, and dysregulated RUNX1 targets were not enriched for platelet-specific GO terms. This attenuation is consistent with the lower feature depth of the proteome (∼3,000 vs ∼15,000 detected features) and with post-transcriptional buffering.

### Integrated transcriptomic and proteomic analysis reveals a concordant RUNX1-FPD platelet signature

To test whether the two platforms reflect a single molecular phenotype, we integrated both datasets by gene symbol in the P/LP vs controls comparison. A total of 2,933 features measured at both the RNA and protein level were identified. RNA and protein fold changes were positively correlated across all shared features (Pearson r = 0.335), and more strongly among features significant on at least one platform (r = 0.415), suggesting that both platforms capture a shared pattern of dysregulation rather than platform-specific noise (Figure 4A). Of the 91 features significantly altered on both platforms, 89 (97.8%) changed in the same direction, including 70 concordantly downregulated and 19 concordantly upregulated features (binomial test, *P* = 1.69 x 10^-24^). As in the transcriptome, concordant downregulation predominated, reinforcing the coordinated suppression seen in each dataset individually.

**Figure 4.**
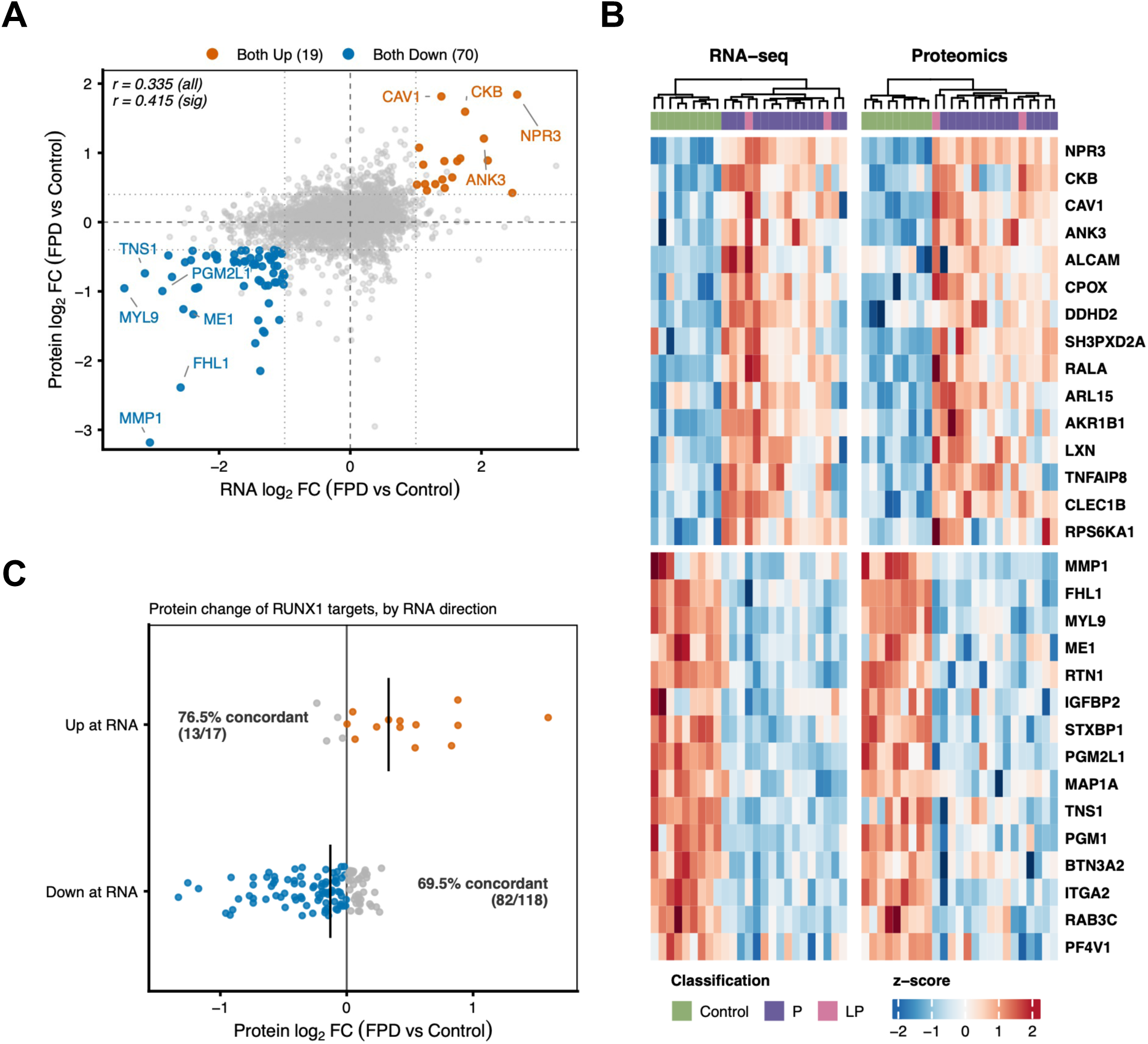
RUNX1-FPD platelets show concordant transcriptomic and proteomic dysregulation. RNA-seq and proteomic data were integrated across features with matched RNA and protein measurements (n = 25). (A) Scatter plot of RNA log_2_ fold change (FC) vs protein log_2_FC (P/LP vs controls). Features concordantly altered on both platforms are colored (orange, upregulated in both, n=19; blue, downregulated in both, n=70). All other features are shown in gray. Pearson correlation coefficients are given for all shared features and for features significant on at least one platform. Dotted lines indicate significance thresholds (|log_2_FC| > 1 for RNA, > 0.4 for protein), and top concordant features are labeled. (B) Heatmap of the top 30 concordant features (ranked by combined effect size, 15 per direction). Colors represent row-wise z-scores, and columns clustered independently within each panel. Sample classification is indicated by the top annotation. (C) Protein log_2_FC for RNA-defined RUNX1 megakaryocyte target genes (GSE24674),^35^ separated by their RNA direction (top, RNA upregulated targets, n=17; bottom, RNA downregulated targets, n=118). Each point represents one target, colored by protein-level direction (orange, upregulated in both; blue, downregulated in both; gray, discordant). The black bar represents the median of each group. The percentage of targets shifting concordantly with their RNA direction is annotated for each group.

Unsupervised clustering of the top concordant features separated RUNX1-FPD from control samples on both platforms, with parallel patterns across RNA and protein (Figure 4B). Regulators of platelet function dominated the concordantly downregulated features, including the contractile/cytoskeletal proteins MYL9 and TNS1; the collagen receptor ITGA2; and the chemokine PF4V1. Concordantly upregulated features included NPR3, CKB and CAV1. Full functional annotation of the 89 concordant features is provided in Supplementary Table 3.

We next focused on RUNX1 targets downregulated at the RNA level that were also quantified in the proteome. Among these 259 downregulated RUNX1-associated genes, 118 had a protein measurement, and 69.5% (82/118) showed reduced protein abundance (Wilcoxon *P* = 3.25 x 10^-9^; sign concordance binomial *P* = 1.38 x 10^-5^; Figure 4C). RUNX1 targets upregulated at the RNA level showed similar concordance (76.5%, 13/17). Because this test assesses only the direction of change, not per-protein significance, it captures the coordinated but buffered protein-level shift that the enrichment analysis was underpowered to detect, showing that reduced expression of RUNX1-associated genes is also seen at the protein level.

To summarize the transcriptomic, proteomic and integrated findings, we mapped representative molecular changes onto a conceptual model of 6 platelet functional programs, defined by the pathways enriched on either platform, spanning megakaryopoiesis and platelet production, adhesion and injury sensing, activation and signaling, granule trafficking and secretion, cytoskeleton and contraction, and coagulation and clot stabilization (Figure 5).

**Figure 5.**
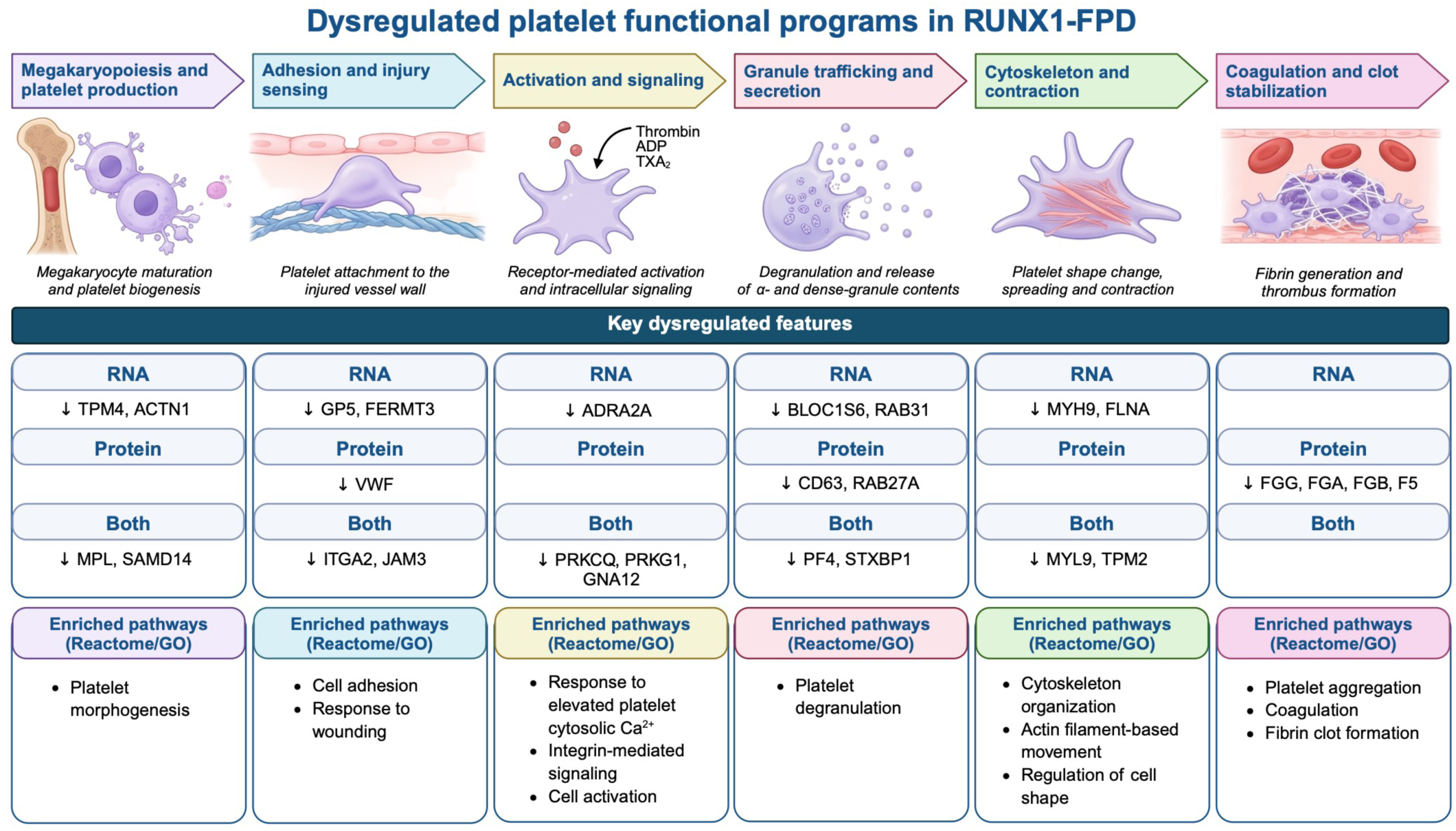
Conceptual model of dysregulated platelet functional programs in RUNX1-FPD. Representative molecular changes from RNA-seq, TMT-based quantitative proteomics, and RNA-protein integration in individuals carrying germline P/LP *RUNX1* variants compared with healthy controls. Changes are mapped to 6 platelet functional programs, defined by the Reactome and GO terms enriched in the transcriptomic and/or proteomic analyses, spanning megakaryopoiesis and platelet production through adhesion and injury sensing, activation and signaling, granule trafficking and secretion, cytoskeleton and contraction, and coagulation and clot stabilization. For each program, representative dysregulated features are grouped by the platform on which they reached significance, with arrows indicating the direction of change in RNA or protein abundance in RUNX1-FPD relative to controls. Selected enriched Reactome and GO terms are listed below each program. Differential thresholds were adjusted *P* < .05 and |log_2_FC| > 1 for RNA-seq and adjusted *P* < .05 and |log_2_FC| > 0.4 for proteomics. Created in BioRender. Menezes, C. (2026) https://BioRender.com/2bwmkw7.

### Multi-method projection of RUNX1 VUS onto the RUNX1-FPD platelet phenotype supports variant interpretation

Having defined a robust P/LP platelet signature, we asked whether the platelets of 10 *RUNX1* VUS carriers (6 distinct variants) resembled those of P/LP carriers or controls. Using a consensus framework of 5 classification methods applied independently to the transcriptome and proteome, we projected each VUS onto the reference set of P/LP and control samples, calling each FPD-like or control-like (Figure 6A). Two of the 6 different variants were classified as FPD-like and 4 as control-like, with concordant consensus calls across both omics platforms (Figure 6B and C). The FPD-like variants were G170R (in 2 related individuals) and the splice-site variant 509-3C>G, all supported unanimously by every method. The 4 control-like variants – N159K, D123H, I366_G367del, and P395L – were supported by at least 4 of the 5 methods on both platforms, with only one N159K carrier (5.2) showing partial FPD support by kNN in RNA-seq (Supplementary Figure 3). Notably, variants identified in multiple individuals were classified concordantly in every case (all 3 N159K carriers, both P395L carriers, and both G170R carriers received the same call), suggesting that the framework captures variant-level effects. Shared genetic background among relatives may also contribute to this concordance. No variant was left uncertain, and the transcriptomic and proteomic classifications agreed for all 10 carriers, providing cross-platform support for each call.

**Figure 6.**
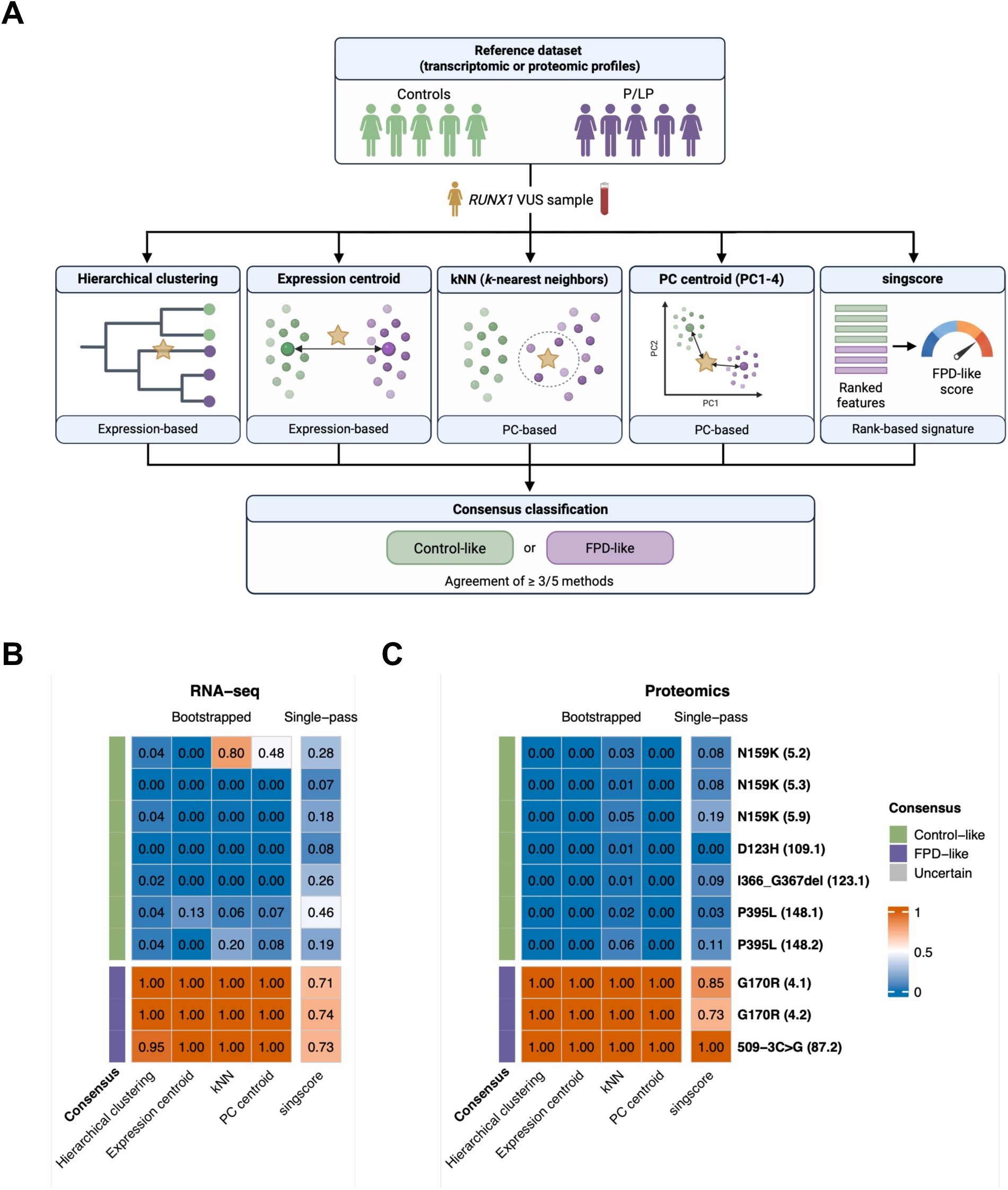
A consensus framework classifies *RUNX1* VUS concordantly across the platelet transcriptome and proteome. (A) Schematic of the VUS classification framework. Each *RUNX1* VUS was projected onto the reference dataset of controls and P/LP samples using 5 complementary methods. A consensus call (Control-like or FPD-like) was made when at least 3 of the 5 methods agree. Created in BioRender. Menezes, C. (2026) https://BioRender.com/v8usolj. (B, C) Summary heatmaps of VUS classification for RNA-seq (B) and proteomics (C). Rows represent each VUS sample, labeled by variant and subject code and grouped by consensus call. Columns represent the 5 methods, separated into the 4 bootstrapped methods and the single-pass singscore. Cell values and color indicate support for either control (lower scores) or FPD classification (higher scores). The consensus annotation bar indicates the final call.

To estimate the accuracy of the framework on samples of known classification, we performed a leave-one-sample-out cross-validation on the reference set, reclassifying each held out control and P/LP sample as a pseudo-VUS (Supplementary Figure 4). For the proteomic dataset, the framework correctly classified 11 of 11 controls and 27 of 28 P/LP samples (97.4% accuracy). The single misclassified sample was the LP variant Q449*, a C-terminal variant, which all 5 methods called control-like. This finding is consistent with our discovery analysis, in which this individual clustered with controls in the platelet proteome despite having a germline *RUNX1* variant and normal platelet counts. In RNA-seq, cross-validation correctly classified all controls and P/LP samples (100% accuracy). Holding out whole families instead of single samples gave identical calls (97.4% proteomics; 100% RNA-seq), including all members of multi-member families. A panel chosen within leave-one-family-out cross-validation kept this accuracy with only 3 proteins (NPR3, GGT1, and TPM2; 97.4%) and reproduced all 10 VUS calls. In addition, R162G, a VUS at the time of our functional study and since reclassified as pathogenic,^13^ was correctly classified as FPD-like in the proteomic cross-validation, providing an additional point of agreement between platelet profiling and established functional assays. The signature was also robust to family structure, age, sex, and CHIP. Accounting for family, age, or sex, or excluding carriers with CHIP, retained 86–98% of differentially expressed features, and VUS calls were unchanged. Together, these results show that platelet profiling can provide complementary functional evidence to support *RUNX1* variant interpretation.

## Discussion

In this study, we performed paired transcriptomic and proteomic profiling of purified platelets from the largest cohort of individuals with germline *RUNX1* variants, comprising 41 RUNX1-FPD patients from 28 unrelated families and 11 healthy controls. Analysis of P/LP samples defined a robust, internally concordant signature of RUNX1-FPD. This signature featured coordinated downregulation of the hemostatic, secretory, and cytoskeletal programs central to platelet function, alongside enrichment of RUNX1 megakaryocyte targets among downregulated features. Projecting VUS onto this signature classified each as either FPD-like or control-like, with concordant calls across both omic platforms. This work extends prior single-platform, smaller-cohort efforts,^21–24^ providing a more complete picture of RUNX1-driven platelet dysfunction and supporting platelet multiomics as a functional readout for variant interpretation.

Our findings are consistent with RUNX1-FPD affecting multiple stages of platelet biology, beginning with altered megakaryocyte programming. Transcriptomic and proteomic changes converged on platelet adhesion, activation, granule secretion, cytoskeletal remodeling, and clot stabilization. Downregulation of genes bound by RUNX1 in primary megakaryocytes suggests that platelets retain a molecular imprint of impaired RUNX1-dependent lineage programming. Because RUNX1 acts within larger transcription factor complexes,^35^ occupancy alone does not establish direct regulation, and the enriched gene set is most accurately described as RUNX1-associated. Nevertheless, experimentally validated direct targets, including MYL9,^25^ PF4,^26^ ITGA2,^27^ and PRKCQ,^28^ were dysregulated, placing previously published single-patient or pedigree findings into a coherent, cohort-level program.

Granule dysfunction emerged as a central feature but appears broader than a numerical dense-granule storage-pool deficiency. RUNX1 directly regulates genes spanning dense-granule biogenesis (BLOC1S6; also known as PLDN), α-granule cargo synthesis (PF4), and vesicular trafficking (RAB1B, RAB31).^26,29,30,36^ Consistent with this, protein changes without corresponding RNA changes were especially prominent among plasma-derived cargo, pointing to altered uptake, trafficking, or secretion rather than impaired megakaryocytic transcription.^37^ This may also explain why granule content and platelet function do not always correlate: a defect in final release can occur even when granule content is near normal,^31^ allowing biogenesis, cargo loading, and agonist-induced release to vary between individuals. Accordingly, aggregometry was abnormal in all individuals tested, whereas fewer than half had reduced dense-granule numbers.^2^

Changes extend to clot initiation and mechanical stabilization, suggesting impairment both before and after secondary agonist release. Reduced collagen adhesion, calcium and integrin signaling, and actin remodeling pathways align with the previously described impaired αIIbβ3 activation and the identification of ITGA2 and TREML1 as RUNX1 targets.^27,38^ The cytoskeletal signature is particularly striking: RUNX1 directly regulates MYL9 and MYH9, which control proplatelet formation, spreading, and contractility,^25,32^ while RUNX1-dependent loss of F13A1 has recently implicated this program in clot contraction.^39^ Altered actomyosin machinery may thus be a major, underappreciated component of RUNX1-FPD.

The platelet defect in RUNX1-FPD has long been described as “aspirin-like”. While this captures the aggregometry pattern (loss of the secondary wave and diminished responses to collagen and epinephrine),^40^ it is mechanistically misleading. In RUNX1-FPD, the cyclooxygenase-thromboxane pathway targeted by aspirin appears intact, with preserved arachidonic acid incorporation and thromboxane A_2_ production.^31^ The affected 12-lipoxygenase pathway, acting through the RUNX1 target ALOX12, is biochemically distinct.^41^ “Aspirin-like” may therefore describe one specific aggregometry tracing, but not the broader molecular disorder.

Differences between the transcriptome and proteome are biological rather than noise. Platelet RNA largely reflects transcripts inherited from megakaryocytes,^42,43^ whereas protein abundance is additionally shaped by selective translation, degradation, secretion, plasma uptake, and platelet age.^37,44–46^ These processes may explain the RNA changes buffered at the protein level, the protein alterations lacking RNA dysregulation, and the contrast between the predominantly downregulated transcriptome and the more balanced proteome. In the proteome, we also observed increased mitochondrial and respiratory signatures alongside reduced translational machinery. These may reflect compensatory remodeling, altered maturation or turnover, or metabolic adaptation rather than enhanced mitochondrial function. Distinguishing causal from compensatory changes will require platelet age markers and direct measurements of metabolism, translation, secretion, and turnover.

We also assessed whether the platelet molecular signature could inform *RUNX1* VUS interpretation. Among the 6 VUS, 3 were shared within families (N159K, G170R, and P395L), and all relatives carrying the same variant were classified concordantly, despite occasional differences in clinical presentation. Five of the 6 variants were also assessed in our recent functional study^13^ using MM-VCEP-recommended assays for PS3/BS3 evidence.^14,16^ Platelet multiomics agreed with all three assay-based reclassifications (G170R to LP; I366_G367del and P395L to likely benign) and with the control-like results for D123H and N159K, which remained VUS since the findings were below the classification threshold. Finally, the splice-site 509-3C>G was confidently classified as FPD-like, an assessment the established assays could not provide. R162G, since reclassified as pathogenic,^13^ was likewise classified as FPD-like in cross-validation. This concordance with established curation assays is an important first step toward validating platelet multiomics for *RUNX1* variant interpretation.

The interpretation of C-terminal RUNX1 variants is a recognized challenge, as RUNX1 proteins with such variants often retain normal DNA binding and localization, and the variants may affect RUNX1 functions that the MM-VCEP-approved assays cannot capture.^13^ Two such variants, Y414* and Q449*, illustrate this. Both are C-terminal nonsense variants predicted to escape nonsense-mediated decay, classified as P/LP, and identified in individuals with normal platelet counts. Nonetheless, their platelet proteomes differed significantly, with only Y414* showing a P/LP signature. Q449* is currently classified as LP because it is a truncating variant absent from population databases, with no functional data applied, placing it at the minimum LP threshold. Neither the carrier nor her affected parent exhibits additional RUNX1-FPD features, raising questions about its pathogenicity. Since the MM-VCEP-approved assays cannot reliably evaluate C-terminal variants, platelet multiomics may be the only functional readout available, and our data place this variant among controls. A benign functional result of this kind could, once validated, suffice to return it to the uncertain category.^16^

Platelet multiomics also offers practical advantages for assessing RUNX1 function. Light transmission aggregometry, the standard platelet function test, requires platelet-rich plasma at a fixed concentration and becomes unreliable at low counts,^47,48^ a substantial limitation in RUNX1-FPD. Eleven individuals had platelet counts too low for reliable aggregometry, yet all were successfully profiled here. The 9 P/LP individuals among them showed the expected disease signature, while the 2 low-count VUS, D123H and P395L, clustered with healthy controls despite their reduced counts. This mismatch between count and phenotype, seen also in Y414*, indicates that the signature reflects per-platelet composition rather than platelet count itself, a major source of sample-to-sample variation. Proteomic profiling only needs relatively low platelet input, an additional advantage in thrombocytopenic patients.

Our study has several limitations. Although VUS classifications agreed with established functional assays, our study lacked known benign or likely benign (B/LB) *RUNX1* variants, which are necessary to apply BS3 functional evidence.^16^ Such variants are rarely reported on molecular testing. Second, all analyses used fresh peripheral blood collected and processed under standardized conditions at a single center to minimize platelet activation. While this ensured sample quality and comparability, it limits the immediate scalability of the approach. Whether the signature can be reproduced using shipped or stored blood remains to be determined.

These limitations define priorities for future work. Adapting the workflow to shipped or stored blood would enable collection at referring centers, facilitating multi-center studies. Independent cohorts will be important to externally validate VUS projection with candidate markers such as NPR3, GGT1, and TPM2 using accessible assays such as ELISA. Comparison with other inherited platelet disorders will establish specificity, and longitudinal follow-up will determine whether the signature tracks leukemia risk. Finally, because the platelet signature clearly distinguishes RUNX1-FPD patients from controls, it may serve as a molecular readout for therapeutic response.

In conclusion, germline RUNX1 dysfunction produces a concordant platelet signature spanning production, granule secretion, adhesion, and clot mechanics. Altered megakaryocyte programming generates platelets with abnormal inherited RNA and protein composition, further shaped by post-transcriptional processes. These findings integrate previously fragmented reports of individual RUNX1 targets into a single cohort-level framework. Beyond defining disease biology, platelet multiomics provides a disease-relevant functional readout that agrees with established assays in *RUNX1* variant interpretation and extends to variants those assays cannot reliably resolve. Therefore, platelet multiomics offers a complementary strategy for variant curation and potentially disease monitoring in RUNX1-FPD.

## Acknowledgments

We would like to thank the patients and families who participated in the RUNX1-FPD natural history study for their generous contributions to this research. We also thank the members of our laboratory and clinical team for their valuable support. We thank the Department of Laboratory Medicine, NIH Clinical Center, for access to their hematology analyzer to count the purified platelet samples. This work was supported by the Intramural Research Programs of the National Human Genome Research Institute and National Cancer Institute, NIH. The contributions of the NIH author(s) are considered Works of the United States Government. The findings and conclusions presented in this paper are those of the author(s) and do not necessarily reflect the views of the NIH or the U.S. Department of Health and Human Services.

## Authorship Contributions

A.C.M. designed the study, collected and processed samples, performed the proteomic data analysis, contributed to the RNA-seq data analysis, integrated and interpreted the data, prepared the figures, and wrote the manuscript. A.G.E. advised on the platelet RNA extraction protocol, prepared the sequencing libraries, and performed and quality-controlled the sequencing. R.J.H. performed protein extraction, peptide preparation, TMT labeling, mass-spectrometry acquisition, and protein identification. T.A. advised on the proteomic strategy and supervised the proteomic data generation. R.Y. performed the RNA-seq data analysis and contributed to writing the methods. D.E.G. and T.G.W. provided bioinformatic support for the transcriptomic analysis. N.T.D. recruited and enrolled study participants, coordinated their study visits, and critically revised the manuscript. S.N.C. and K.M.C. coordinated patient visits and facilitated patient sample collections. J.H. facilitated the mass-spectrometry studies. P.P.L. supervised and helped design the study, provided mentorship, interpreted the results, and critically revised the manuscript. All authors reviewed and approved the final manuscript.

## Data Sharing Statement

Raw bulk RNA-seq and TMT-based quantitative proteomics data generated in this study were deposited in dbGaP/AnVIL under accession phs004227.v1.p1. Additional data are available from the corresponding author on request.

