## Supplementary Methods, Tables and Figures for "Platelet multiomics defines a RUNX1 dysfunction signature that informs variant interpretation in familial platelet disorder"

#### *Peripheral blood collection and platelet isolation*

Fresh peripheral blood was collected into ACD tubes, and platelet rich plasma was obtained by low-speed centrifugation, with prostaglandin E1 added to minimize platelet activation. Platelets were pelleted, and contaminating leukocytes and erythrocytes were depleted by magnetic-activated cell sorting (Milteny Biotec, Bergisch Gladbach, Germany). Platelet concentration and purity were then assessed by complete blood count with differential on a Sysmex XN-350 hematology analyzer (Sysmex, Kobe, Japan). Purified platelets were divided into 2 aliquots, one stored as dry pellet at -80°C for proteomics, and the other lysed in TRIzol (Thermo Fisher Scientific, Waltham, MA) and stored at -80°C for RNA isolation.

#### *Platelet RNA isolation and library preparation*

Total RNA was purified from TRIzol lysates using the RNA Clean-Up and Concentration Micro-Elute Kit (Norgen Biotek, Thorold, ON, Canada) according to the manufacturer’s instructions, and RNA concentration and integrity were assessed before library preparation. Ribosomal RNA was depleted using the NEBNext rRNA Depletion Kit v2 (Human/Mouse/Rat; New England Biolabs, Ipswich, MA). Libraries were prepared using the NEBNext Ultra II Directional RNA Library Prep with Sample Purification Beads kit and sequenced on an Illumina NextSeq 2000 (Illumina, San Diego, CA) using P2 XLEAP-SBS 200-cycle reagents in a 2 x 100 bp format.

##### *RNA-seq data processing*

Raw reads were evaluated with FastQC and MultiQC and post-alignment quality control used QoRTs. Reads were aligned to GENCODE human release 45 (GRCh38.p14) with STAR, and transcript abundance was quantified with RSEM. RSEM was run with the --forward-prob 0 and --estimate-rspd options. For visualization and clustering only, data were variance-stabilized and batch effects removed with the removeBatchEffect function in limma. In total, 5 samples were excluded due to poor RNA integrity or low aligned read counts.

##### *Protein extraction and TMT labeling*

Platelet pellets containing an equal number of platelets per sample were lysed in EasyPep lysis buffer with universal nuclease, and protein concentration was determined by BCA assay. Platelet proteins were reduced, alkylated, digested with trypsin (17 h, 37°C) using the EasyPep kit. Peptides were labeled with TMTpro reagents, and further quenched with hydroxylamine/formic acid, combined by batch with the reference pool, cleaned on EasyPep 96-well plates, and dried. Labeled peptides were fractionated by high-pH reversed-phase chromatography into 7 fractions for analysis.

##### *LC-MS/MS acquisition*

Peptide fractions were analyzed on a Dionex U3000 RSLC coupled to an Orbitrap Eclipse mass spectrometer (Thermo Fisher Scientific) with a FAIMS Pro Duo interface, using an approximately 190-minute gradient. Spectra were acquired in data-dependent mode with MS1 scans in the Orbitrap at 120,000 resolution and MS2 scans at 15,000 resolution using TurboTMT for reporter-ion quantification.

##### *Proteomic data processing*

MS files were searched in Proteome Discoverer 2.4 (Sequest) against the UniProt human database (August 2023), with full tryptic specificity, up to 2 missed cleavages, variable methionine oxidation, fixed cysteine carbamidomethylation, and TMTpro on lysine and peptide N-termini. False discovery rate was controlled at 1% with Percolator. Intensities were $\log_2$ transformed, with zero values treated as missing, and missing values were imputed with MinProb (quartile 0.01) Two samples were excluded for low signal intensity.

##### *Functional enrichment and RUNX1 target analysis*

RNA analyses used genes tested by DESeq2 as the background universe, whereas proteomic analyses used all quantified proteins. Proteomic input lists used the FDR threshold only, without a fold-change cutoff. Protein interaction networks were built in STRING v12.0 (minimum combined score 700).

##### *Sensitivity analyses*

Sensitivity analyses of the differential signatures modeled family as a correlated block, adjusted for age or sex, or excluded carriers with CHIP, and VUS were reclassified with each resulting signature.

##### *VUS projection*

Hierarchical clustering, expression centroid correlation, *k*-nearest neighbors, and principal component centroid distance methods used bootstrap resampling of the reference groups (100,000 iterations). Singscore was applied as a single-sample rank-based method.[1] For the bootstrap methods, the FPD-like score reflected the proportion of valid iterations assigning a

VUS to the P/LP group. Performance was assessed separately for RNA-seq and proteomics by holding out each known control or P/LP sample in turn and treating it as a pseudo-VUS. The differential signature was recalculated without that sample, which was then classified using the same methods and consensus rule. Accuracy was calculated as the proportion assigned to their known classification, with uncertain calls counted as incorrect. The same procedure was repeated holding out all members of a family together (leave-one-family-out). Minimal protein panels were selected within each leave-one-family-out fold as the top-ranked proteins (limma), scored as the mean z-score of upregulated minus downregulated proteins, and classified at the midpoint between the training control and P/LP means.

##### *Software and package versions*

Analyses were performed in R v4.6.1 with Bioconductor v3.23. Read alignment and quantification used STAR v2.7.11b and RSEM v1.3.1, with FastQC v0.12.1, MultiQC v1.34, and QoRTs v1.3.6 for quality control. Differential expression used DESeq2 v1.52.0, and differential abundance and batch-effect removal used limma v3.68.5. Functional enrichment used clusterProfiler v4.20.3 and ReactomePA v1.56.0. Single-sample scoring used singscore v1.32.0. Protein interaction networks were built in STRING v12.0.

### Supplementary Table 1 – Purity of platelet samples used for multiomics assessed by complete blood count.

| Parameter | Overall (n=52)[1] |
| --- | --- |
| Purified platelet concentration, $x10^3/\mu L$ | 75 (54-128) |
| Residual WBC, $x10^3/\mu L$ | ≤ background limit (0.1) in all samples |
| Residual RBC, $x10^6/\mu L$ | ≤ background limit (0.02) in all samples |

[1]Median (Q1-Q3)

Residual white blood cell (WBC) and red blood cell (RBC) counts were at or below the analyzer's acceptable background limits (WBC $\leq 0.1 \times 10^3/\mu L$; RBC $\leq 0.02 \times 10^6/\mu L$) in all measured samples.

### Supplementary Table 2 – Clinical and demographic characteristics of FPD patients included in this study.

| Characteristic | Overall (n=52)[1] | Controls (n=11)[1] | P/LP RUNX1 (n=31)[1] | VUS RUNX1 (n=10)[1] | P value[2] |
| --- | --- | --- | --- | --- | --- |
| Age at sampling, years | 41 (31-54) | 49 (37-62) | 37 (22-46) | 54 (41-63) | 0.02 |
| Female sex | 30 (58%) | 8 (73%) | 14 (45%) | 8 (80%) | 0.1 |
| Platelet count, $x10^9/L$ | 127 (101-160) | 243 (215-303) | 124 (93-150) | 122 (104-142) | <0.001 |
| CHIP detected | 15 (29%) | 0 (0%) | 13 (42%) | 2 (20%) | 0.015 |

[1]Median (Q1-Q3); n(%)

[2]Kruskal-Wallis rank sum test; Fisher’s exact test

### Supplementary Table 3 – Summary of dysregulated features at both RNA and protein level in RUNX1-FPD platelets.

| Gene name | Protein | Direction | RNA $log_2FC$ | RNA adj *P* | Protein $log_2FC$ | Prot adj *P* | Functional categories |
|---|---|---|---|---|---|---|---|
| AKR1B1 | P15121 | Up | 2.470 | 1.54E-18 | 0.422 | 1.04E-03 | Lipid, redox & heme metabolism |
| ALCAM | Q13740 | Up | 2.097 | 4.04E-07 | 0.890 | 2.55E-02 | Immune/inflammatory signaling & cell death |
| ANK3 | Q12955 | Up | 2.037 | 2.37E-07 | 1.206 | 1.95E-06 | Cytoskeleton, contraction & mechanosensing |
| ARL15 | Q9NXU5 | Up | 1.049 | 4.68E-03 | 1.075 | 8.70E-07 | Vesicle trafficking & granule secretion |
| CARMIL1 | Q5VZK9 | Up | 1.141 | 3.01E-05 | 0.549 | 1.06E-02 | Cytoskeleton, contraction & mechanosensing |
| CAV1 | Q03135 | Up | 1.389 | 2.70E-04 | 1.815 | 8.13E-09 | Signaling, Ca2+ & cyclic nucleotides |
| CKB | P12277 | Up | 1.751 | 9.04E-10 | 1.594 | 2.86E-04 | Energy & carbohydrate metabolism |
| CLEC1B | Q9P126 | Up | 1.404 | 1.87E-05 | 0.616 | 1.00E-05 | Platelet receptors, adhesion & thrombus stabilization |
| CPOX | P36551 | Up | 1.677 | 6.36E-06 | 0.920 | 3.16E-07 | Lipid, redox & heme metabolism |
| DDHD2 | O94830 | Up | 1.632 | 4.21E-09 | 0.880 | 1.86E-03 | Lipid, redox & heme metabolism |
| DENND4A | Q7Z401 | Up | 1.017 | 3.36E-03 | 0.541 | 2.46E-07 | Vesicle trafficking & granule secretion |
| DERA | Q9Y315 | Up | 1.440 | 3.52E-07 | 0.493 | 7.08E-03 | Energy & carbohydrate metabolism |
| LXN | Q9BS40 | Up | 1.555 | 1.25E-04 | 0.645 | 1.79E-06 | Megakaryocyte lineage & platelet production |
| NPR3 | P17342 | Up | 2.546 | 2.29E-12 | 1.841 | 1.38E-12 | Signaling, Ca2+ & cyclic nucleotides |
| RALA | P11233 | Up | 1.976 | 9.96E-11 | 0.589 | 1.33E-06 | Vesicle trafficking & granule secretion |
| RPS6KA1 | Q15418 | Up | 1.297 | 1.75E-06 | 0.548 | 4.82E-03 | Signaling, Ca2+ & cyclic nucleotides |
| SH3PXD2A | Q5TCZ1 | Up | 1.435 | 7.90E-06 | 0.881 | 1.62E-08 | Cytoskeleton, contraction & mechanosensing |
| SMAD1 | Q15797 | Up | 1.169 | 7.88E-07 | 0.455 | 5.88E-04 | Megakaryocyte lineage & platelet production |
| TNFAIP8 | O95379 | Up | 1.112 | 2.25E-03 | 0.830 | 1.43E-03 | Immune/inflammatory signaling & cell death |
| ACOX1 | Q15067 | Down | -1.296 | 7.45E-12 | -0.919 | 3.72E-11 | Lipid, redox & heme metabolism |
| AKT2 | P31751 | Down | -1.045 | 5.81E-11 | -0.456 | 1.04E-03 | Signaling, Ca2+ & cyclic nucleotides |
| BTN3A1 | O00481 | Down | -2.195 | 4.62E-16 | -0.487 | 3.40E-02 | Immune/inflammatory signaling & cell death |
| BTN3A2 | P78410 | Down | -2.349 | 7.95E-12 | -0.957 | 4.90E-03 | Immune/inflammatory signaling & cell death |
| CAMK2D | Q13557 | Down | -1.662 | 6.28E-17 | -0.412 | 1.01E-04 | Signaling, Ca2+ & cyclic nucleotides |
| CASP4 | P49662 | Down | -1.108 | 1.80E-04 | -0.418 | 3.15E-04 | Immune/inflammatory signaling & cell death |
| COTL1 | Q14019 | Down | -1.622 | 6.53E-09 | -0.923 | 1.17E-06 | Cytoskeleton, contraction & mechanosensing |
| CSRP1 | P21291 | Down | -1.172 | 4.87E-05 | -0.739 | 1.74E-09 | Cytoskeleton, contraction & mechanosensing |
| DNM1 | Q05193 | Down | -2.774 | 1.85E-18 | -0.481 | 2.22E-03 | Vesicle trafficking & granule secretion |
| DSTN | P60981 | Down | -1.397 | 4.80E-12 | -0.836 | 1.33E-08 | Cytoskeleton, contraction & mechanosensing |
| DUSP22 | Q9NRW4 | Down | -1.777 | 1.32E-09 | -0.559 | 3.11E-03 | Signaling, Ca2+ & cyclic nucleotides |
| DUSP3 | P51452 | Down | -1.250 | 4.48E-07 | -0.491 | 7.07E-05 | Signaling, Ca2+ & cyclic nucleotides |
| DYNLT3 | P51808 | Down | -1.614 | 1.57E-06 | -0.568 | 2.33E-02 | Vesicle trafficking & granule secretion |
| EFNB1 | P98172 | Down | -1.755 | 1.04E-09 | -0.608 | 4.40E-06 | Platelet receptors, adhesion & thrombus stabilization |
| EIF1AX | P47813 | Down | -1.215 | 1.54E-08 | -0.549 | 1.07E-02 | RNA, translation & protein homeostasis |
| EVI5L | Q96CN4 | Down | -1.990 | 1.46E-21 | -0.740 | 1.12E-04 | Vesicle trafficking & granule secretion |
| EVL | Q9UI08 | Down | -1.201 | 1.48E-12 | -0.521 | 1.81E-03 | Cytoskeleton, contraction & mechanosensing |
| FHL1 | Q13642 | Down | -2.587 | 1.30E-08 | -2.388 | 2.94E-11 | Cytoskeleton, contraction & mechanosensing |
| FSTL1 | Q12841 | Down | -2.032 | 2.20E-12 | -0.540 | 3.47E-02 | ECM, proteoglycans & vascular remodeling |
| GLCE | O94923 | Down | -1.125 | 3.67E-06 | -0.872 | 1.54E-04 | ECM, proteoglycans & vascular remodeling |
| GNA12 | Q03113 | Down | -1.600 | 3.11E-15 | -0.567 | 3.07E-04 | Signaling, Ca2+ & cyclic nucleotides |
| IGF2BP2 | Q9Y6M1 | Down | -1.393 | 3.49E-11 | -0.512 | 1.65E-04 | RNA, translation & protein homeostasis |
| IGFBP2 | P18065 | Down | -1.372 | 4.69E-04 | -2.149 | 7.10E-05 | ECM, proteoglycans & vascular remodeling |
| IL17RA | Q96F46 | Down | -1.242 | 2.90E-09 | -1.173 | 4.48E-07 | Immune/inflammatory signaling & cell death |
| ITGA2 | P17301 | Down | -2.319 | 1.73E-11 | -0.942 | 4.46E-08 | Platelet receptors, adhesion & thrombus stabilization |
| JAM3 | Q9BX67 | Down | -1.050 | 4.09E-03 | -0.454 | 1.08E-02 | Platelet receptors, adhesion & thrombus stabilization |
| LOXL3 | P58215 | Down | -2.404 | 2.02E-13 | -0.414 | 1.44E-02 | ECM, proteoglycans & vascular remodeling |
| LPP | Q93052 | Down | -2.066 | 2.34E-22 | -0.472 | 3.52E-07 | Cytoskeleton, contraction & mechanosensing |
| LY6G6F | Q5SQ64 | Down | -1.522 | 3.02E-07 | -0.519 | 3.40E-07 | Platelet receptors, adhesion & thrombus stabilization |
| MAP1A | P78559 | Down | -1.448 | 4.89E-03 | -1.750 | 1.67E-04 | Cytoskeleton, contraction & mechanosensing |
| MAPKAPK2 | P49137 | Down | -1.745 | 4.80E-10 | -0.572 | 3.05E-06 | Signaling, Ca2+ & cyclic nucleotides |
| ME1 | P48163 | Down | -2.545 | 2.66E-10 | -1.257 | 1.35E-03 | Energy & carbohydrate metabolism |
| MMP1 | P03956 | Down | -3.056 | 1.79E-08 | -3.183 | 1.31E-09 | Platelet receptors, adhesion & thrombus stabilization |
| MPL | P40238 | Down | -1.569 | 7.66E-07 | -0.694 | 2.16E-03 | Megakaryocyte lineage & platelet production |
| MTMR2 | Q13614 | Down | -1.712 | 6.12E-12 | -0.592 | 1.60E-04 | Vesicle trafficking & granule secretion |
| MYL9 | P24844 | Down | -3.445 | 3.63E-22 | -0.955 | 1.30E-08 | Cytoskeleton, contraction & mechanosensing |
| MYO18A | Q92614 | Down | -1.156 | 2.62E-09 | -0.632 | 5.53E-08 | Cytoskeleton, contraction & mechanosensing |
| PAWR | Q96IZ0 | Down | -1.445 | 2.16E-16 | -0.616 | 4.80E-04 | Immune/inflammatory signaling & cell death |
| PCK2 | Q16822 | Down | -1.039 | 1.75E-06 | -0.806 | 1.71E-04 | Energy & carbohydrate metabolism |
| PDLIM7 | Q9NR12 | Down | -1.385 | 1.19E-09 | -0.410 | 1.40E-04 | Cytoskeleton, contraction & mechanosensing |
| PF4 | P02776 | Down | -1.112 | 4.00E-02 | -0.632 | 2.86E-03 | Immune/inflammatory signaling & cell death |
| PF4V1 | P10720 | Down | -1.330 | 3.16E-02 | -1.573 | 1.97E-03 | Immune/inflammatory signaling & cell death |
| PGM1 | P36871 | Down | -2.366 | 1.63E-19 | -0.957 | 1.40E-06 | Energy & carbohydrate metabolism |
| PGM2L1 | Q6PCE3 | Down | -2.865 | 3.40E-43 | -0.996 | 2.68E-05 | Energy & carbohydrate metabolism |
| PLXNA4 | Q9HCM2 | Down | -2.048 | 1.63E-17 | -0.487 | 1.16E-02 | Platelet receptors, adhesion & thrombus stabilization |
| PPP1R3E | Q9H7J1 | Down | -1.222 | 3.67E-06 | -0.517 | 1.50E-04 | Energy & carbohydrate metabolism |
| PRKAR1B | P31321 | Down | -1.484 | 3.89E-05 | -0.616 | 1.39E-03 | Signaling, Ca2+ & cyclic nucleotides |
| PRKCQ | Q04759 | Down | -1.172 | 1.12E-07 | -0.491 | 1.06E-05 | Signaling, Ca2+ & cyclic nucleotides |
| PRKG1 | Q13976 | Down | -1.016 | 4.18E-04 | -0.902 | 1.33E-05 | Signaling, Ca2+ & cyclic nucleotides |

| Gene name | Protein | Direction | RNA $log_2FC$ | RNA adj *P* | Protein $log_2FC$ | Prot adj *P* | Functional categories |
| --- | --- | --- | --- | --- | --- | --- | --- |
| PURA | Q00577 | Down | -1.595 | 2.55E-23 | -0.409 | 5.00E-04 | RNA, translation & protein homeostasis |
| QSOX1 | O00391 | Down | -1.149 | 1.63E-06 | -0.871 | 8.30E-03 | ECM, proteoglycans & vascular remodeling |
| RAB3C | Q96E17 | Down | -2.718 | 1.97E-23 | -0.791 | 5.77E-04 | Vesicle trafficking & granule secretion |
| RCAN3 | Q9UKA8 | Down | -1.161 | 1.21E-06 | -0.495 | 8.00E-03 | Signaling, Ca2+ & cyclic nucleotides |
| RHOF | Q9HBH0 | Down | -1.021 | 1.87E-03 | -0.739 | 7.25E-04 | Cytoskeleton, contraction & mechanosensing |
| RTN1 | Q16799 | Down | -2.393 | 1.05E-14 | -1.332 | 1.42E-06 | Vesicle trafficking & granule secretion |
| SAMD14 | Q8IZD0 | Down | -1.768 | 1.58E-03 | -0.466 | 3.32E-02 | Megakaryocyte lineage & platelet production |
| SH3BGRL2 | Q9UJC5 | Down | -2.035 | 4.23E-11 | -0.489 | 1.46E-06 | RNA, translation & protein homeostasis |
| SIDT1 | Q9NXL6 | Down | -1.082 | 7.80E-04 | -1.414 | 2.44E-05 | RNA, translation & protein homeostasis |
| SLC27A4 | Q6P1M0 | Down | -1.461 | 9.68E-12 | -0.596 | 2.81E-05 | Lipid, redox & heme metabolism |
| SMTN | P53814 | Down | -1.309 | 1.75E-05 | -1.596 | 4.91E-10 | Cytoskeleton, contraction & mechanosensing |
| SNCA | P37840 | Down | -1.162 | 7.62E-06 | -0.402 | 9.63E-03 | Vesicle trafficking & granule secretion |
| STXBP1 | P61764 | Down | -2.056 | 1.06E-15 | -1.410 | 4.07E-09 | Vesicle trafficking & granule secretion |
| SUMO3 | P55854 | Down | -1.343 | 7.42E-12 | -0.640 | 4.17E-05 | RNA, translation & protein homeostasis |
| TMEM63B | Q5T3F8 | Down | -1.251 | 1.74E-06 | -0.915 | 5.21E-06 | Signaling, Ca2+ & cyclic nucleotides |
| TNS1 | Q9HBL0 | Down | -3.132 | 4.56E-36 | -0.740 | 9.84E-03 | Cytoskeleton, contraction & mechanosensing |
| TPM1 | P09493 | Down | -1.369 | 5.59E-07 | -0.856 | 1.06E-07 | Cytoskeleton, contraction & mechanosensing |
| TPM2 | P07951 | Down | -1.403 | 1.78E-07 | -1.419 | 1.05E-11 | Cytoskeleton, contraction & mechanosensing |
| TRPC6 | Q9Y210 | Down | -1.006 | 1.07E-04 | -0.770 | 2.18E-03 | Signaling, Ca2+ & cyclic nucleotides |
| VIL1 | P09327 | Down | -2.519 | 5.17E-23 | -0.580 | 1.40E-03 | Cytoskeleton, contraction & mechanosensing |
| XYLT2 | Q9H1B5 | Down | -2.430 | 6.17E-26 | -0.549 | 5.91E-05 | ECM, proteoglycans & vascular remodeling |

### Supplementary Figure 1

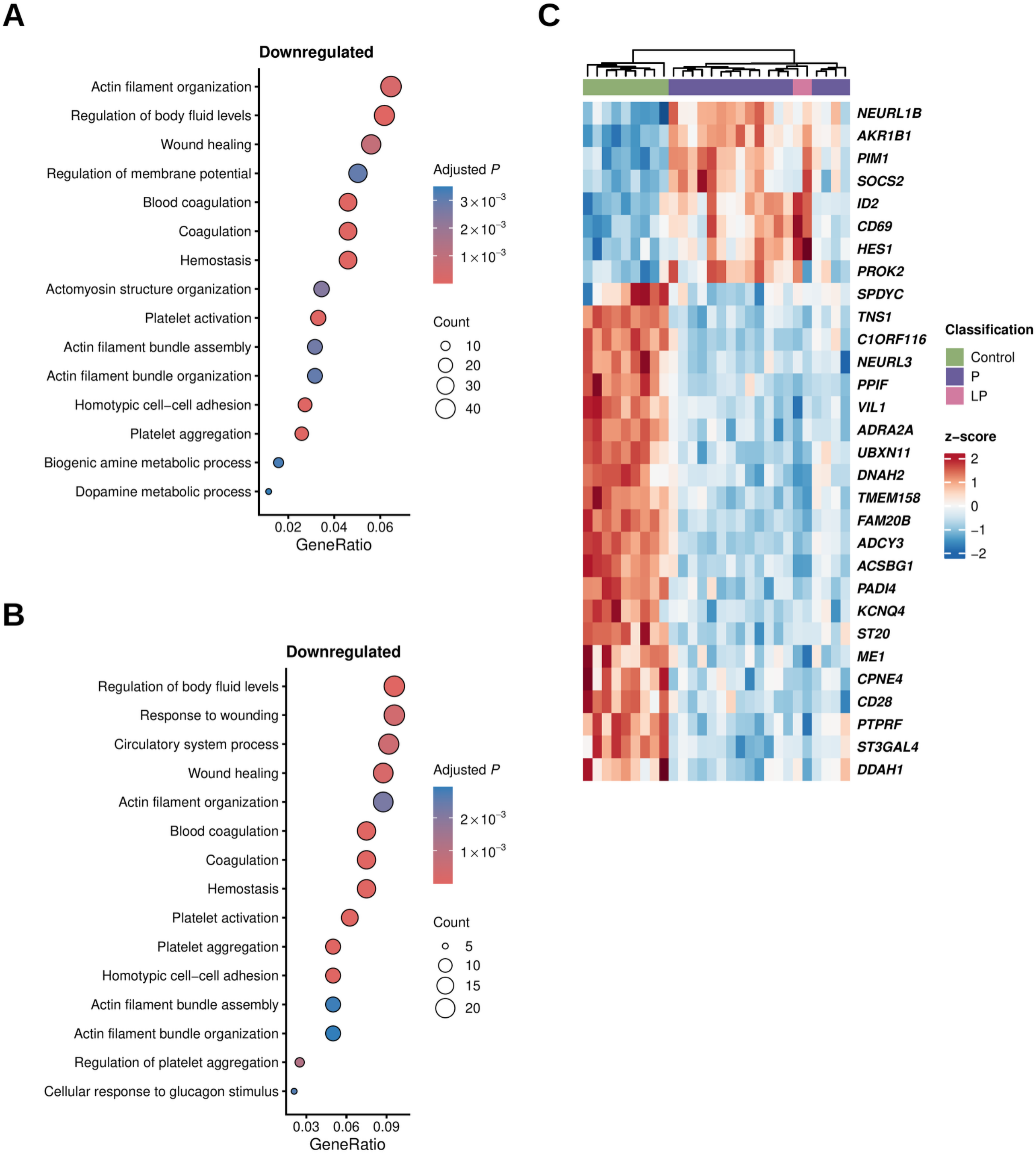



**Supplementary Figure 1 – Transcriptomic alterations in RUNX1-FPD platelets.** (A) Gene Ontology Biological Process (GO BP) enrichment analysis of downregulated genes in RUNX1-FPD (adjusted $P < .05$, |log2 fold change (FC) | > 1). Top 15 enriched terms shown, ranked by GeneRatio. Dot size = gene count, color = adjusted P. (B) GO BP enrichment analysis of downregulated genes in RUNX1-FPD platelets that are also RUNX1 megakaryocyte ChIP-seq targets (GSE24674, Tijssen et al, 2011). Top 15 enriched terms shown. (C) Heatmap of the top 30 dysregulated RUNX1 megakaryocyte target genes in RUNX1-FPD, ranked by |log2FC|. Columns clustered by similarity, and classification annotation on top.

### Supplementary Figure 2

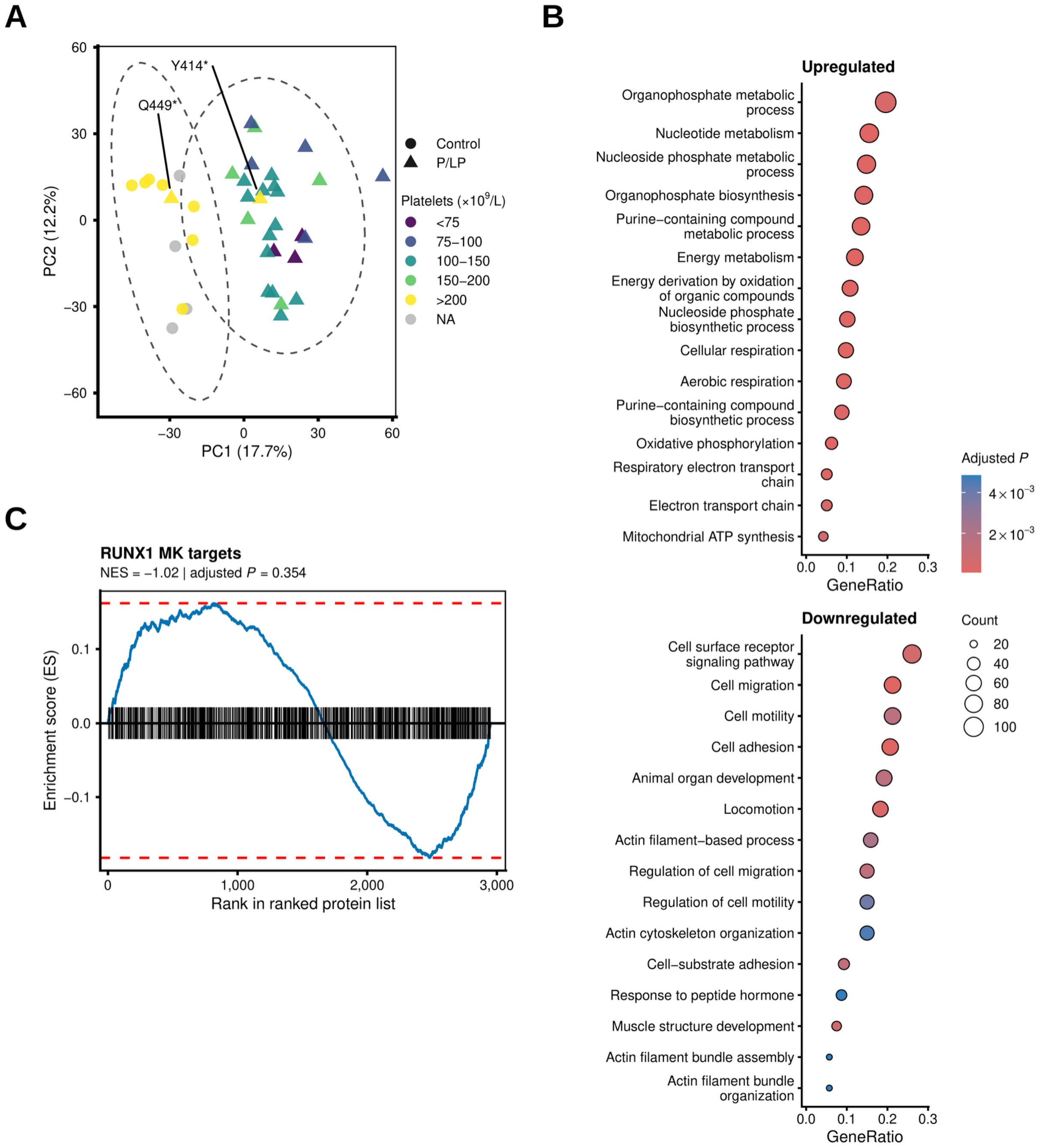



**Supplementary Figure 2 – Proteomic alterations in RUNX1-FPD platelets.** (A) PCA of platelet proteomes with samples colored by platelet count ($×10^9$/L). NA indicates unavailable counts. Circles, controls; triangles, P/LP. (B) GO BP enrichment analysis of upregulated (top) and downregulated (bottom) proteins in RUNX1-FPD platelets (adjusted $P < .05$). Top 15 terms are shown, ranked by GeneRatio. Dot size = protein count, color = adjusted P. (C) Gene set enrichment analysis of RUNX1 megakaryocyte target proteins (GSE24674; Tijssen et al, 2011) against proteins ranked by differential abundance in RUNX1-FPD vs control platelets. The negative normalized enrichment score (NES = –1.02, adjusted $P = .35$) indicates a non-significant trend towards downregulation of RUNX1 targets, concordant in direction with the transcriptome. Vertical ticks mark RUNX1 target positions in the ranked list.

### Supplementary Figure 3

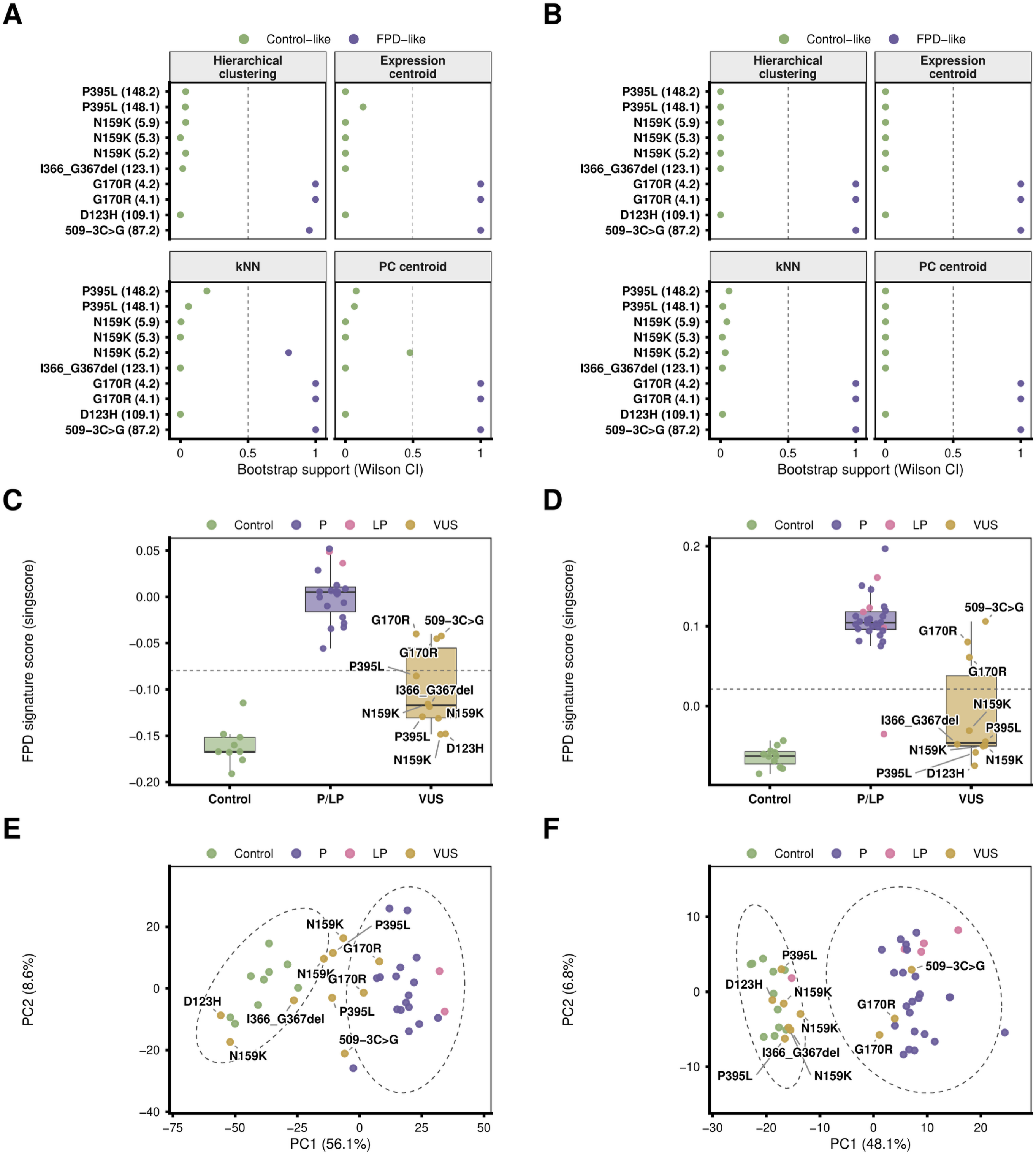


**Supplementary Figure 3 – Multi-method projection of RUNX1 VUS onto the platelet transcriptomic and proteomic signatures.** (A, B) Per-method classification support for each VUS across the 4 bootstrap methods, for RNA-seq (A) and proteomics (B), colored by call. Error bars, Wilson 95% confidence intervals. Dashed line = 0.5 threshold. (C, D) FPD signature score using singscore for control, P/LP, and VUS samples, for RNA-seq (C) and proteomics (D), colored by classification. Dashed line = midpoint between control and P/LP means. (E, F) PCA in signature space with VUS projected onto the reference axes, for RNA-seq (E) and proteomics (F). Ellipses show the control and P/LP reference groups. VUS are labeled by variant.

### Supplementary Figure 4

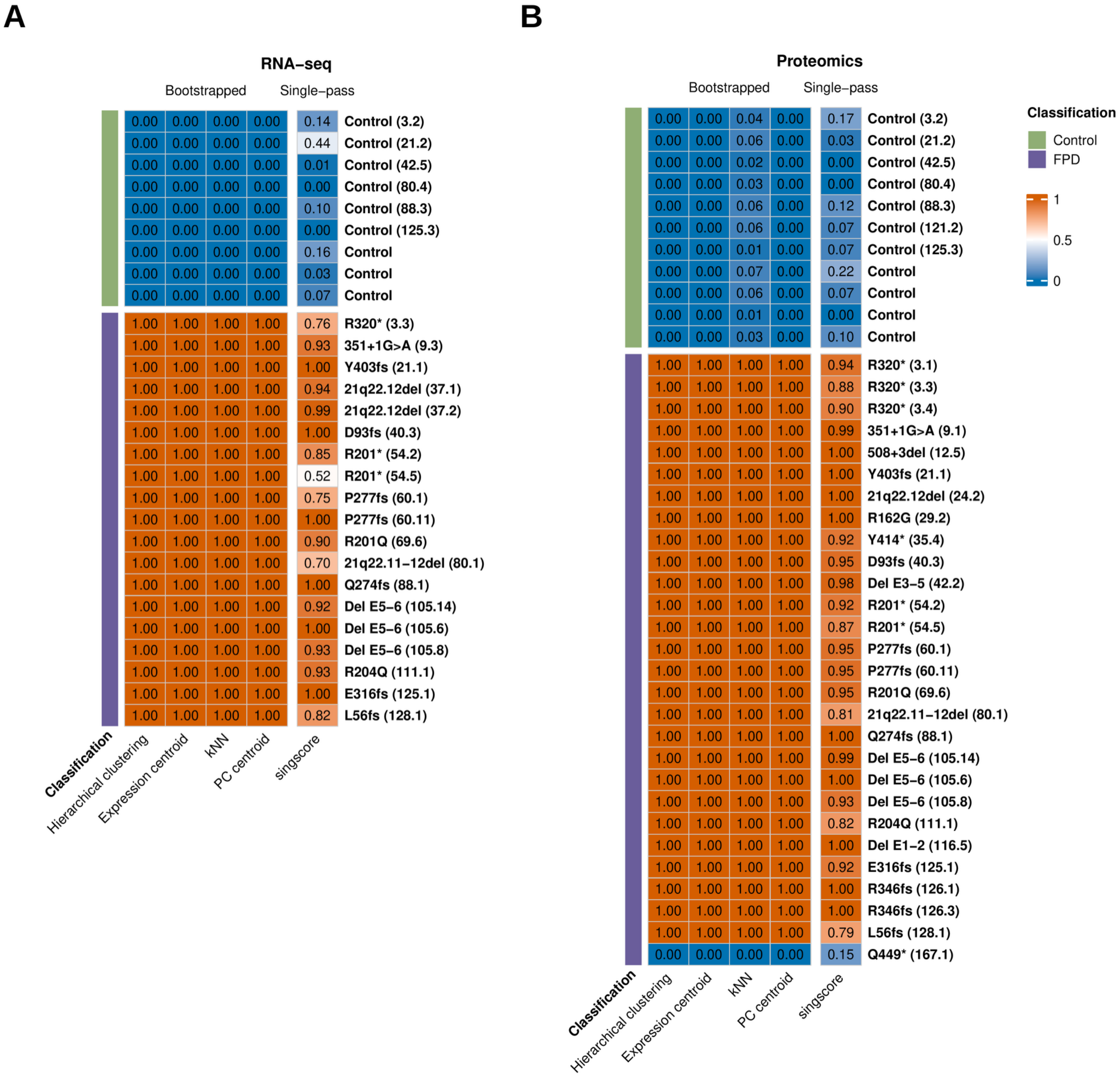


**Supplementary Figure 4 – Leave-one-sample-out cross-validation of the classification framework on reference samples.** (A, B) Each control and P/LP reference sample was held out in turn and reclassified by the 5-method consensus framework, for RNA-seq (A) and proteomics (B). Rows are held-out samples labeled by variant and subject code, grouped by their true classification. Classifiers are grouped by bootstrap resampling vs single-pass. Cell color indicates score (blue, control-like; orange, FPD-like).
